# DKK4 defines boundaries between Wnt-activity^hi^ and Wnt-activity^lo^ cells to form and pattern hair follicles

**DOI:** 10.64898/2026.12.13.773420

**Authors:** Mingang Xu, Houda Khatif, Hirofumi Teshima, Yuhang Zhang, Mariam Abdelghaffar, Gabriela G. Loots, Ruth Schmidt-Ullrich, Dianqing Wu, John W. Tobias, Thomas E. Woolley, Andrew L. Krause, Hisham Bazzi, Sarah E. Millar

## Abstract

Initiation of hair follicle development requires Wnt/β-catenin signaling, which is initially broadly active in murine epidermis and dermis, and gradually becomes confined to specific locations where primary hair follicle placodes form. This process has been suggested to involve a Turing mechanism in which Wnt ligands and longer-range secreted Wnt inhibitors, whose expression is activated by Wnt signaling, compete to generate a regular array of Wnt-activity^hi^ spots. However, few specific inhibitors responsible for hair follicle patterning have been identified. The secreted Wnt inhibitor DKK4 is a strong candidate to be involved in this process, as it is a direct Wnt target and is expressed in ectodermal placodes as they emerge. To test its functional requirements, we deleted the *Dkk4* gene in mice. This resulted in formation of enlarged and string-like Wnt-active placodes in the embryonic head, limbs and dorsum, as predicted by the Turing model, and unexpectedly uniform medium-level Wnt activity in flank skin adjacent to the mammary line, that was associated with an absence of discrete placodes. scRNA-seq of *Dkk4*-null flank skin revealed increased expression of Wnt target genes and secreted Wnt inhibitors, including *Sostdc1*, which was markedly upregulated around the mammary line, and dysregulation of downstream signaling pathways critical for placode and dermal condensate formation. Co-deletion of *Sostdc1* with *Dkk4* normalized the pattern of placode development in head, limb and dorsal skin, and restored placode and dermal condensate formation in flank skin. The rescued placodes displayed elevated expression of the Wnt inhibitor CTGF and Wnt inhibitory co-receptor LRP4 suggesting that CTGF-LRP4 interactions provide a backup mechanism for patterning placodes in the absence of *Dkk4* and *Sostdc1*. These data show that DKK4 participates in a delicate balance of Wnt pathway activators and inhibitors required to establish the boundaries between Wnt-activity^hi^ and Wnt-activity^lo^ cells that permit formation of discrete placodes. Our findings further reveal an unexpected influence of the developing mammary field on hair follicle patterning and uncover the existence of a compensatory mechanism that can pattern primary placodes in the absence of *Dkk4* and *Sostdc1*.

## Introduction

Hair follicle development provides an accessible system for understanding patterning mechanisms in mammalian development. In mice, whisker hair follicles initiate around embryonic day (E)12.5^1^. By contrast, body hair follicle development occurs in three sequential waves during embryogenesis^2^. The first wave initiates at approximately E13.5-E14, followed by a second wave from around E15.5 and a third wave around E17-E18, giving rise respectively to guard hairs (first wave), awl and auchene hairs (second wave), and zigzag hairs (third wave). These temporally distinct waves reflect precise developmental processes orchestrated by complex interactions among molecular signaling pathways.

Hair follicle development starts with the formation of an epidermal thickening, known as a placode^2^, and requires activation of Wnt/β-catenin signaling in both the surface epithelium and the underlying dermis^3^. Placode morphogenesis is driven by tightly coordinated cellular behaviors, including changes in the cell cycle and downward migration of progenitor cells^4, 5^. The placodes serve as signaling centers, triggering the formation of dermal condensates (DCs), which are essential for placode downgrowth and hair follicle morphogenesis^6–8^.

The formation, maintenance and progression of placodes rely on several key signaling pathways, including those driven by canonical Wnt/β-catenin, Bone Morphogenetic Protein (BMP), Sonic Hedgehog (SHH), and Ectodysplasin A receptor (EDAR). These signaling cascades coordinate epithelial-mesenchymal tissue interactions to ensure the proper number, size, and distribution of hair follicles across the skin^9–22^. Among these pathways, Wnt/β-catenin signaling is indispensable for placode induction and maintenance: activation of canonical Wnt signaling induces premature and ectopic placode formation^20, 21^, while loss or blockade of Wnt signaling abrogates placode development^10, 22^. Therefore, precisely regulated spatial and temporal Wnt signaling is essential for proper placode morphogenesis and patterning.

A key emerging concept in hair follicle patterning is the interplay between Wnt activators and inhibitors, which together are thought to form a self-organizing reaction–diffusion system^23^, consistent with the observation that initially broad Wnt activity becomes progressively restricted during hair follicle morphogenesis^9, 24^. Notably, in the African striped mouse, the Wnt modulator SFRP2 regulates the patterning of pigment stripes^25^. However, the specific requirements for other Wnt inhibitors, including those required for placode patterning in laboratory mice (*Mus musculus*), remain largely unknown. Understanding how Wnt signaling and its inhibitors regulate hair placode formation and patterning during embryonic development has the potential to reveal strategies for regenerating hair follicles in healed wounds and burn scars, which are often hairless^26, 27^.

The secreted Wnt inhibitor DKK4 is expressed in mouse hair follicle and other ectodermal placodes as they emerge, and is a direct Wnt target gene, making it a strong candidate for involvement in placode patterning^23, 28^. To test this hypothesis, we investigated the roles of *Dkk4* through in vivo loss of function experiments and integrative scRNA-seq analyses of epidermal and dermal compartments, complemented by genetic and molecular assays. These experiments revealed that loss of *Dkk4* disrupts placode formation, alters dermal fibroblast lineage progression, and triggers upregulation of alternative Wnt antagonists including *Sostdc1*. Unexpectedly, we found that co-deletion of *Sostdc1* and *Dkk4* completely rescued the abnormal hair follicle placode patterning seen in the absence of *Dkk4* alone, uncovering the existence of unanticipated compensatory mechanisms for hair follicle patterning.

## Results

### Expression of secreted Wnt inhibitors in developing ectodermal placodes

Dickkopf (DKK) proteins are secreted antagonists of the canonical Wnt/β-catenin pathway that function by binding to membrane localized Kremen proteins and LRP5/6 Wnt co-receptors, causing internalization of Wnt–Frizzled–LRP5/6 complexes^29^. Previous work indicated that *Dkk4* is expressed in hair follicle pre-placodes and developing placodes^28^ at E14.5 and E16, while *Dkk1* is expressed in the dermis around the developing HF DC around E14.5^28, 30^. To identify secreted inhibitors that could potentially participate in Turing-like mechanisms to pattern hair follicle placodes, we examined the detailed expression of DKK family members at successive stages of placode development.

Whole-mount in situ hybridization (ISH) on E11.5 and E14.5 mouse embryos using DIG-labeled *Dkk1*, *Dkk2* and *Dkk4* probes showed that at E11.5, *Dkk1* localized to the areas around vibrissa but not mammary placodes; *Dkk2* expression was absent from developing ectodermal appendages; and *Dkk4* was strongly expressed in the vibrissa and mammary placodes (Supplementary Fig. 1a-c). At E14.5, *Dkk1* and *Dkk4* showed similar expression in developing body hair placodes to their patterns in E11.5 vibrissae, while *Dkk2* expression was undetectable in trunk skin (Supplementary Fig. 1d-f).

Enrichment of *Dkk4* in primary hair follicles prompted us to focus on its detailed expression dynamics across the three waves of hair follicle development. Like its expression in primary hair follicle placodes at E14.5, *Dkk4* localized to developing secondary (E15.5) and tertiary (E18.5) placodes; however, its levels were reduced in later-developing compared with primary placodes (Supplementary Fig. 1g–i). The progressive decrease in *Dkk4* expression levels in later-developing placodes was also evident from analysis of integrated single-cell datasets spanning E13.5^15^, E14.5^15^, E15.5^15^, E16.5^31^, and P0^32^, which include placodes from all three hair follicle waves (Supplementary Fig. 1j-l). The dynamic expression pattern displayed by *Dkk4* suggested that it may play its most prominent roles during the initiation of primary hair follicle placodes.

Several additional secreted Wnt antagonists also exhibited dynamic expression patterns during successive waves of placode formation. *Ccn2* (encoding Connective Tissue Growth Factor (CTGF)) displayed a spatial–temporal pattern closely resembling that of *Dkk4*, whereas *Notum* expression was markedly upregulated at later stages of embryonic skin development (Supplementary Fig. 1l). The placode markers *Shh* and *Lhx2* showed increased expression in primary placodes at E14.5 and later stages compared with E13.5, consistent with published data^33^, while *Lef1* levels were consistent across developmental stages (Supplementary Fig. 1m).

### DKK4 interacts with the inhibitory Wnt co-receptor LRP4 in developing placodes

Like *Dkk4*, expression of *Lrp4* is enriched in the placodes of diverse skin appendages, including mammary glands, hair follicles, and vibrissae^12, 34, 35^, differing from the expression of other LRP family genes, such as *Lrp5* and *Lrp6*^33^. LRP4 modulates Wnt/β-catenin signaling in a context-dependent manner by interacting with both Wnt ligands and their antagonists^36^. Mutation of *Lrp4* alters mammary gland placode development and delays hair follicle development^35^. Whole mount RNAscope fluorescent multiplex assays showed co-localization of *Dkk4* and *Lrp4* in developing mammary gland placodes (Fig. 1a-c, white arrows). RNAscope assays also revealed scattered *Dkk4* signals around the mammary line (Fig. 1b, c, yellow arrows), a region where early-stage body hair follicles typically begin to emerge^28, 35^. Whole mount immunofluorescence (IF) revealed overlapping patterns of LRP4 and DKK4 protein expression in developing hair follicle placodes (Fig. 1d-f).

**Figure 1.**
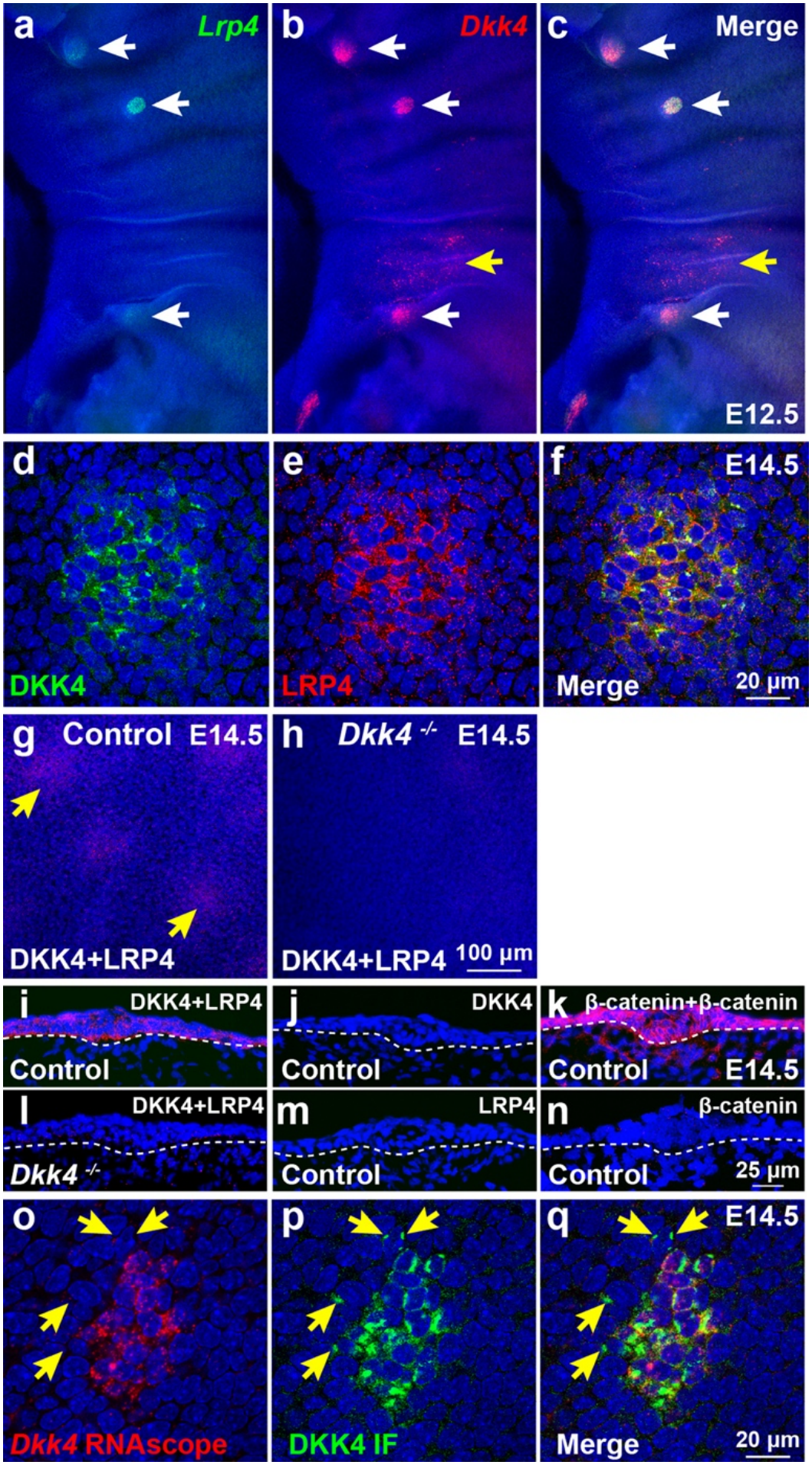
DKK4 protein interacts with LRP4 in developing appendages and diffuses out of placodes. (a - c) Whole mount RNAscope fluorescent multiplex assay for *Dkk4* (red) and *Lrp4* (green) in E12.5 mouse embryos. White arrows indicate mammary buds. Yellow arrows indicate expression adjacent to the mammary line. (d - f) Whole mount IF for DKK4 (green) and LRP4 (red) proteins showing their overlapping expression in an E14.5 primary hair follicle placode. (g, h) Whole-mount proximity ligation assay (PLA) for DKK4 and LRP4 showing that they directly interact in E14.5 control skin (g, arrows). PLA in *Dkk4*-null skin serves as a negative control (h). (i - n) PLA for DKK4 and LRP4 reveals their direct interaction in skin sections from control (i) but not *Dkk4*-null (l) embryos. PLA with one antibody only provides additional negative controls (j, m, n); PLA with two different antibodies to β-catenin serves as a positive control (k). (o - q) Whole mount dual ISH and IF assay with *Dkk4* probe and antibody showing that DKK4 protein diffuses out of the placode beyond its site of mRNA expression (arrows). N≥3 mice were analyzed per genotype per experimental condition.

To ask whether LRP4 and DKK4 proteins interact *in situ*, we performed whole mount proximity ligation assays (PLA) using DKK4 and LRP4 antibodies on E14.5 embryos (Fig. 1g, h) and embryonic skin sections (Fig. 1i-n). Specificity of the DKK4 antibody was confirmed by whole mount IF of E14.5 control and *Dkk4^−/−^* embryos (Supplementary Fig. 1n, o), generated as described below. Robust DKK4-LRP4 PLA signals were detected in developing hair follicles of control embryos, indicating proximity of DKK4 and LRP4 (Fig. 1g, i). *Dkk4* mutant skin (Fig. 1h, l), or wild-type skin stained with only one antibody (Fig. 1 j, m, n), provided negative controls; beta-catenin antibody pairs served as a positive control for PLA (Fig. 1k).

### DKK4 protein is diffusible in vivo

Although *Dkk4* mRNA is a well-established placode marker, whether DKK4 protein diffuses beyond its site of expression as predicted for a Turing-type inhibitor, has not been reported. To examine the distribution of DKK4 protein relative to its mRNA during placode formation, we performed whole mount dual ISH and IF. These assays demonstrated that DKK4 protein diffuses at least several cell diameters beyond the placode cells that express *Dkk4* mRNA (Fig. 1o-q, yellow arrows). These data demonstrate that DKK4 has the potential to function both cell-autonomously and non-cell-autonomously within the developing hair follicle microenvironment in vivo.

### Loss of *Dkk4* disrupts hair follicle placode patterning

To elucidate the functional roles of *Dkk4* in hair follicle development, we generated two independent lines of mice carrying null alleles of *Dkk4* (Supplementary Fig. 2a-f). In the first line, termed *Dkk4^tm1nullMill^*, we deleted exons 2 – 4 of *Dkk4* that encompass the coding region (Supplementary Fig. 2a). Deletion was confirmed by Southern blot and by whole-mount ISH using a DIG-labeled probe targeting the 3’ untranslated region (UTR) of *Dkk4* (Supplementary Fig. 2b-d). In the second *Dkk4* knockout line, *Dkk4^tm1nullBaz^*, we used CRISPR-mediated gene editing to engineer a minimal genomic deletion in which an 89 bp region within exon 1, including the start codon (ATG), was deleted (Supplementary Fig. 2e). A downstream ATG codon is out of frame, and any resulting translation would produce a truncated protein unrelated to DKK4. In line with this, expression of full-length DKK4 protein was reduced in *Dkk4^tm1nullBaz/+^* skin and absent in *Dkk4^tm1nullBaz/tm1nullBaz^* skin (Supplementary Fig. 2f). The data reported below were generated using *Dkk4^tm1nullMill^* mice except where indicated.

Whole-mount ISH and RNAscope assays for *Ctnnb1* mRNA, encoding β-catenin, marked developing mammary buds in the trunk skin of control embryos at E13.5, while discrete hair follicle placodes had not yet formed (Fig. 2a). In contrast, *Dkk4^tm1nullMill^*-null embryos exhibited accelerated pre-placode development and elongated, string-like pre-placodal structures close to the mammary buds (Fig. 2b, arrowhead). At E14.5, discrete expression of *Ctnnb1* localized to primary hair placodes in a regular array across the surface of control embryos (Fig. 2c). At this stage, *Dkk4* mutant embryos exhibited several abnormalities: *Ctnnb1*^+^ placodes appeared fused or enlarged in certain regions, forming broad, stripe-like structures (Fig. 2d, red arrowhead), as predicted for the effects of loss of an inhibitor in Turing models^23, 24, 37^. Unexpectedly, however, discrete *Ctnnb1*^+^ structures were reduced or absent in the flank region of mutant embryos (Fig. 2d, green arrowhead). Similar aberrant expression patterns were observed for the hair follicle placode marker *Wnt10b* in *Dkk4* mutant embryos at E14.5 (Fig. 2e, f).

**Figure 2.**
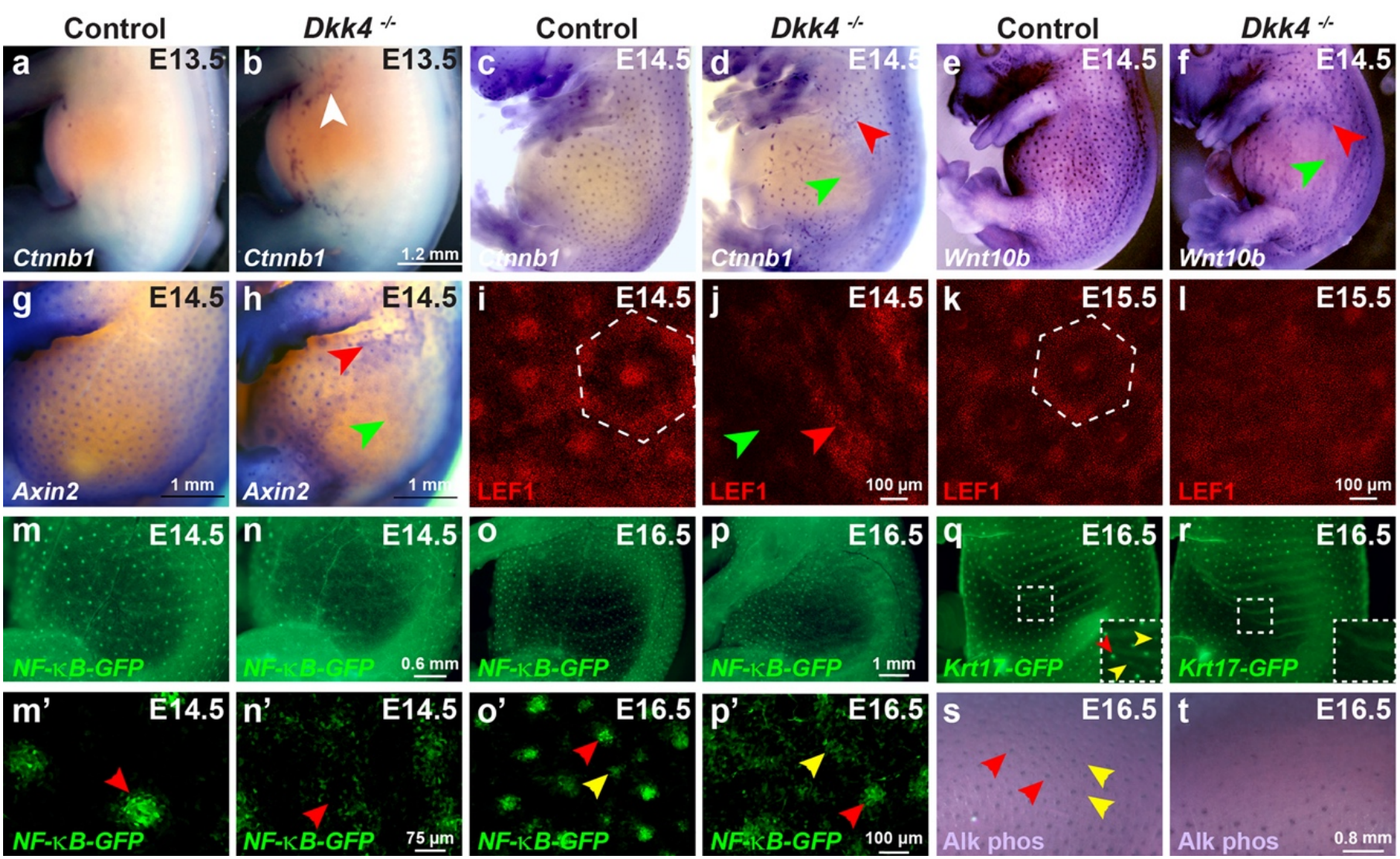
Loss of *Dkk4* disrupts hair follicle placode development and Wnt signaling in region-specific patterns. (a - h) Whole-mount ISH for the Wnt target and effector *Ctnnb1* (encoding β-catenin), the placode marker *Wnt10b*, and the Wnt target *Axin2* at the indicated stages reveals premature and aberrant *Ctnnb1* expression (a, b, white arrowhead), formation of enlarged and string-like patterns of placode formation and Wnt activity (c - h, red arrowheads), and absence of discrete placode formation in a specific region of flank skin (c - h, green arrowheads) in *Dkk4^tm1nullMill/tm1nullMill^* (a-f) and *Dkk4^tm1nullBaz/tm1nullBaz^* (g, h) embryos compared with littermate controls. (i - l) Whole-mount IF with LEF1 antibody at E14.5 (i, j) and E15.5 (k, l) demonstrates loss of the normal hexagonal pattern of Wnt activity in *Dkk4^tm1nullMill^* mutant skin. (m - p’) Whole-mount imaging of control and *Dkk4^tm1nullMill/tm1nullMill^ NF-κB–GFP* reporter embryos at E14.5 (m, m’, n, n’) and E16.5 (o, o’, p, p’) shows impaired formation of primary (red arrowheads) and secondary (yellow arrowheads) hair placodes in *Dkk4* mutants. Panels (m’ - p’) show enlarged views of images in (m - p). (q, r) Whole-mount imaging of *Krt17–GFP* reporter embryos at E16.5 confirms abnormal primary and delayed secondary hair placode development in mutant skin. Higher magnification views of the boxed areas are indicated. (s, t) Whole-mount alkaline phosphatase (Alk phos) staining at E16.5 reveals loss of primary follicles (red arrowheads) and delayed maturation of secondary follicles (yellow arrowheads) in flank skin of *Dkk4^tm1nullMill/tm1nullMill^* mutants. N≥3 mice were analyzed per genotype per experimental condition.

Because *Dkk4* encodes an antagonist of canonical Wnt/β-catenin signaling, we asked whether *Dkk4* ablation disrupted the pattern of Wnt activity by analyzing expression of the direct Wnt target genes *Axin2* and *Lef1* (Fig. 2g-l). In control embryos at E14.5, *Axin2* mRNA and LEF1 protein exhibited characteristic hexagonal, honeycomb-like expression patterns (Fig. 2g, i, dashed lines). These patterns reflect localized Wnt activation in regularly spaced foci surrounded by Wnt-inhibited inter-placodal zones, consistent with a reaction–diffusion–based patterning mechanism driven by competing Wnt activators and inhibitors. In homozygous *Dkk4^tm1nullBaz^* (h) and *Dkk4^tm1nullMill^* (j) mutants, the hexagonal Wnt activity pattern was disturbed. Expression of *Axin2* mRNA and LEF1 protein appeared in elongated, string-like structures in much of the trunk skin (Fig. 2h, j, red arrowheads) and was diffused and diminished in areas adjacent to the mammary field (Fig. 2h, j, green arrowheads). These disorganized patterns of Wnt activity persisted through at least E15.5 (Fig. 2k, l).

Persistence of aberrant patterning of Wnt activity in flank skin at E15.5 suggested that secondary hair follicle development, which normally initiates at intersecting sites of high Wnt activity furthest from the primary placodes (vertices of the hexagonal shapes indicated in Fig. 2i, k), might be disturbed in *Dkk4* mutants. To test this, we crossed *NF-κB-GFP* or *Krt17-GFP* reporter lines into the *Dkk4^tm1nullMill^* mutant line, allowing for imaging of placode development. Whole-mount imaging of *Dkk4^tm1nullMill^* mutants and littermate controls at E14.5 and E16.5 revealed marked reduction and disorganization of primary hair follicle placodes (red arrowheads in Fig. 2m’ – r) and a delay in secondary hair follicle placode formation (yellow arrowheads in Fig. 2o’ – r) in mutant flank skin.

Alkaline phosphatase staining for hair follicle DCs and dermal papillae at E16.5 (Fig. 2s, t) and postnatal day (P) 0.5 (Supplementary Fig. 2j, k) confirmed absence of primary hair follicles in flank skin at both stages. Analysis of independently generated *Dkk4^tm1nullBaz^* mutants similarly revealed decreased primary hair follicle development in trunk skin and their absence in flank skin at E18.5 (Supplementary Fig. 2g-i). Development of secondary and tertiary hair follicles was apparent in *Dkk4^tm1nullBaz^* and *Dkk4^tm1nullMill^* mutant flank skin by E18.5, and P0.5, respectively (Supplementary Fig. 2g-k), indicating that, while normal timing of secondary hair follicle formation in flank skin depends on *Dkk4*, they are eventually able to form. Tertiary hair follicle development appeared unaffected by loss of *Dkk4* (Supplementary Fig. 2i). Thus, the mechanisms regulating secondary and tertiary hair follicle development differ from those required for primary hair follicles.

### Single-cell RNA sequencing reveals stalled placode development in *Dkk4* mutants

To investigate how *Dkk4* regulates hair follicle placode patterning at the cellular and molecular levels, we conducted single-cell RNA sequencing (scRNA-seq) on dorsal flank skin from control and *Dkk4* mutant embryos at E13.5 (*Dkk4^tm1nullBaz^* line) and E14.5 (*Dkk4^tm1nullMill^* line). For E13.5 samples, only the isolated epidermis was used for single-cell analysis, while full-thickness skin was used at E14.5.

As an initial step, we integrated the datasets from all four samples after regressing out cell cycle effects. Major cell types were annotated based on the expression of well-characterized marker genes for embryonic skin (Supplementary Fig. 3a, b). Keratinocyte populations were extracted from the integrated dataset and subjected to detailed annotation for downstream analyses. Using established marker genes for embryonic skin keratinocytes, we identified periderm (*Krt8*^hi^), three differentiating populations (*Krt10*^hi^), four basal populations (*Col17a1*^hi^), and a distinct placode population (*Bmp2*^hi^) (Supplementary Fig. 3c, d). The Differentiating-1 cluster retained *Col17a1* expression but also expressed *Notch1*, indicating a transitional state from basal to suprabasal identity. UMAP analysis revealed broadly similar distributions across the four datasets (Supplementary Fig. 3e); however, the E14.5 samples contained two unique populations—Differentiating-3 and Basal-4 (Supplementary Fig. 3c). Differentiating-3 cells expressed late differentiation markers such as *Ivl* and exhibited low levels of *Hist1h1b*, a gene associated with cell proliferation, suggesting these cells are undergoing terminal differentiation and initiating epidermal barrier formation. In contrast, the Basal-4 population expressed cell cycle regulators including *Ccnb2* and *Hist1h1b* and showed slightly elevated *Krt10* expression relative to other basal clusters. The precise functional identity of the Basal-4 population remains to be elucidated.

Comparative analysis of control and *Dkk4* mutant samples at E13.5 and E14.5 revealed altered placode cell populations, with pronounced changes at E14.5 (Supplementary Fig. 3e, dashed boxes). Closer analysis revealed loss of cells expressing mature placode markers and accumulation of cells expressing pre-placode markers in E14.5 mutants (Fig. 3a, showing enlarged views of the regions outlined in Supplementary Fig. 3e). As expected, *Dkk4*, normally expressed in both early and late placodes, was nearly absent in mutants at both stages (Fig. 3b, Supplementary Fig. 3f), confirming efficient gene deletion. In line with loss of this Wnt inhibitor, expression of the Wnt target and effector gene *Ctnnb1* (encoding β-catenin) was elevated in mutant placodes and epidermal basal cells (Supplementary Fig. 3f-i). The number of cells expressing the direct Wnt target genes *Lef1* and *Axin2* was also elevated in placode populations, including both immature and mature states (Supplementary Fig. 3h). Interestingly, however, expression of these target genes was significantly downregulated in Basal-3 epidermal cells in mutant flank skin (Supplementary Fig. 3g, i). In line with this, differential gene expression and GO analysis revealed downregulation of additional genes involved in Wnt signaling in mutant Basal-3 epidermal cells, including *Fzd10, Cacybp, Wls, and Vcan* (Supplementary Fig. 3g).

**Figure 3.**
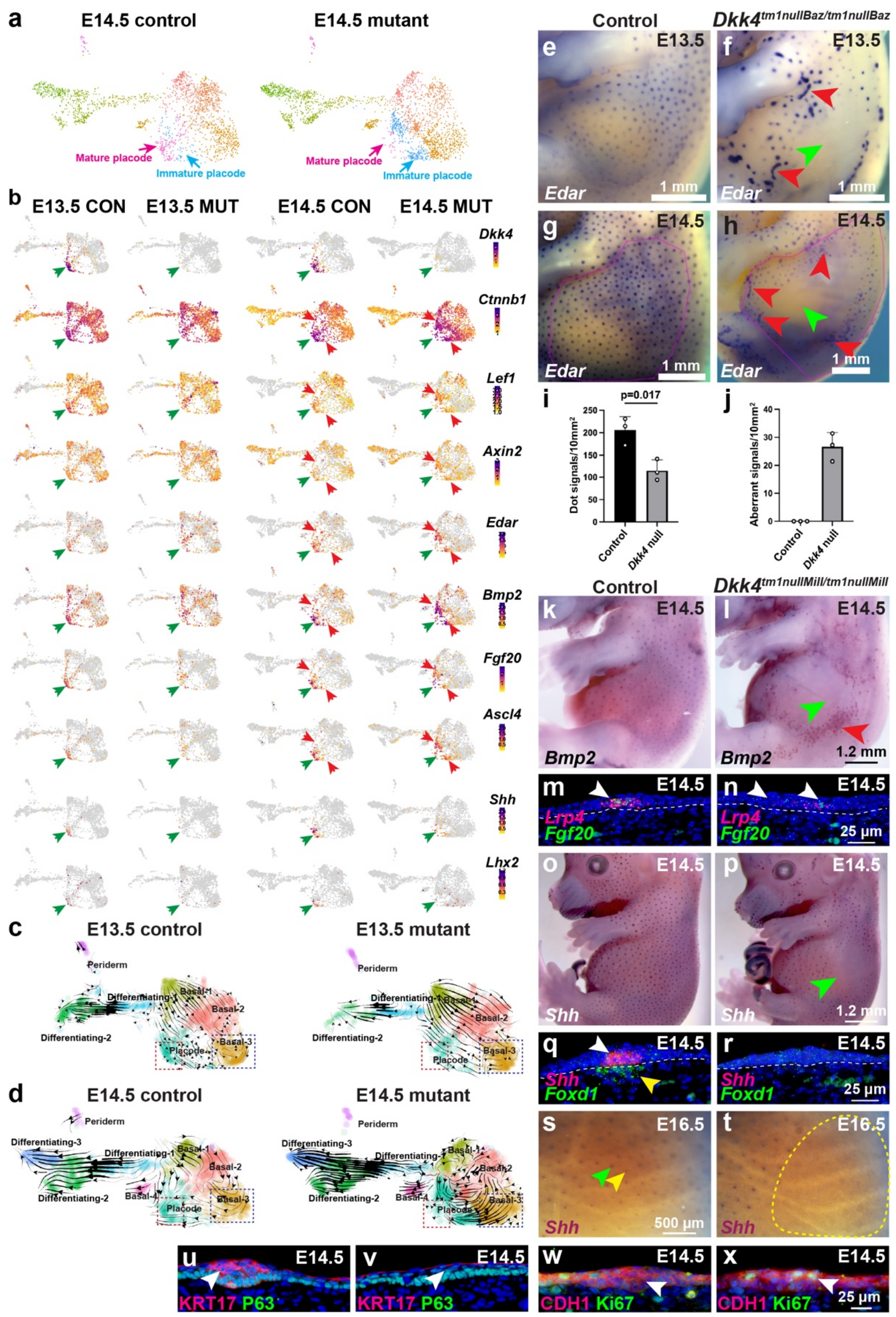
Single-cell RNA-seq analysis of epidermal keratinocytes reveals stalled hair follicle placode formation in *Dkk4* mutants. (a) Sub-clustering of placode populations at E14.5 (indicated by boxed areas in Supplementary Fig. 3e) reveals distinct immature and mature placode states in controls; the immature population accumulates, and mature placode cells are lost, in *Dkk4*-null skin. (b) UMAP plots of E13.5 and E14.5 *Dkk4*-null and control littermate pre-placode and placode cells for *Dkk4*; Wnt pathway genes *Ctnnb1*, *Lef1* and *Axin2*; early placode markers *Edar*, *Bmp2*, *Fgf20*, and *Ascl4*; and mature placode markers *Shh* and *Lhx2*. Wnt pathway genes and early placode markers show increased expression outside the defined placode region in E14.5 mutants (red arrowheads); expression of mature placode markers is diminished in the E13.5 and E14.5 mutants (green arrowheads). (c, d) RNA velocity analysis of E13.5 (c) and E14.5 (d) samples, with velocity vector fields projected onto UMAP plots using the Dynamo package. Arrows represent local average velocity, and dashed outlines mark disrupted differentiation streams within placode and basal-3 clusters in *Dkk4*-null mutants. (e - h) Whole mount ISH for *Edar* at E13.5 (e, f; n=4 per genotype) and E14.5 (g, h; n=3 per genotype) reveals accumulation of transcripts in string-like structures (red arrowheads) and loss of discrete signal in flank skin (green arrowheads) in *Dkk4^tm1nullBaz^* mutants. (i, j) Quantitation of loss of discrete *Edar*^+^ placode signals (i) and the presence of aberrant string-like structures (j) in E14.5 *Dkk4^tm1nullBaz^* mutants. An area of approximately 8 mm², outlined in red in (g, h) was analyzed for each embryo; normal, string-like, and clustered *Edar* signals were quantified; string-like and clustered signals were combined and defined as “aberrant signals”. N=3 per genotype; p= 0.017 for (i) (Student’s t-test); a p value could not be calculated for (j) because the control values were all zero. (k, l) Whole mount ISH for *Bmp2* in E14.5 control littermate and *Dkk4^tm1nullMill^* mutants confirms its enhanced expression in immature string-like structures (red arrowhead) and loss of discrete expression in mutant flank skin (green arrowhead). (m, n) RNAscope of skin sections reveals expanded domains but decreased levels of *Fgf20* and *Lrp4* expression in E14.5 *Dkk4* mutant skin (arrowheads). (o, p) Whole mount ISH shows decreased *Shh* expression in *Dkk4* mutant flank skin at E14.5 (green arrowhead), indicating absence of mature primary hair follicle placodes. (q, r) RNAscope confirms absent expression of *Shh* (white arrowhead) and the DC marker *Foxd1* (yellow arrowhead) in E14.5 *Dkk4* mutant flank skin. (s, t) Whole mount ISH shows absence of *Shh* expression in *Dkk4* mutant flank skin at E16.5, indicating loss of mature primary hair follicle placodes (green arrowhead) and delayed maturation of secondary placodes (yellow arrowhead). The area of flank skin lacking hair follicles is outlined with a red dashed line in (t). (u - x) IF staining of E14.5 flank skin sections showing reduced expression of the mature placode marker KRT17 (u, v), and increased proliferation in thickened placode-like structures in mutant flank skin epidermis compared with control placodes (w, x). N≥3 samples were analyzed per experimental condition in (e - x).

UMAP visualization of placode markers provided further evidence that the failure of formation of discrete placode structures in mutant flank skin described in Figure 2 was due to an arrest of placode formation at the pre-placode stage. Markers of early-stage placodes including *Ctnnb1*, *Lef1*, *Axin2*, *Edar*, *Bmp2*, *Fgf20*, and *Ascl4* were enriched in the immature cluster within *Dkk4* mutant skin at E14.5 (Figure 3b, red arrowheads), whereas expression of markers of mature placodes, including *Shh* and *Lhx2*, was markedly reduced at E13.5 and E14.5 (Fig. 3b, green arrowheads). In line with these data, differential gene expression and GO analysis within the placode keratinocyte populations, which cover both immature and mature placodes, revealed downregulation in mutant flank skin of *Shh* and its transcriptional target *Ptch2*, as well as Wnt pathway genes associated with later stages of placode formation, including *Wnt10a*, *Wnt10b*, and *Krem2* (Supplementary Fig. 3f). These data also revealed reduced expression of *Ccn2*, encoding CTGF, a Wnt and BMP inhibitor, and upregulation of BMP signaling-related genes including *Rgmb, Fst, Id1, Id2* and *Id3* in mutant flank skin (Supplementary Fig. 3f).

To assess how loss of *Dkk4* affects dynamic cell state transitions, we performed RNA velocity analysis on control and mutant samples at E13.5 and E14.5. In all samples, cells progressed along a trajectory from transitional basal keratinocytes (*Col17a1*^hi^, *Notch1*^hi^)—a population associated with early epidermal commitment—toward differentiating suprabasal cells (*Col17a1*^lo^, *Krt10*^hi^) (Fig. 3c, d). In control skin, velocity vectors also revealed a distinct divergence toward the placode lineage, indicating active specification of hair follicle fate. By contrast, E14.5 *Dkk4* mutant samples exhibited disrupted or stalled velocity streams, particularly within the placode and Basal-3 clusters, suggesting impaired fate commitment and failure to fully establish placode identity (Fig. 3d).

To validate the scRNA-seq data, we carried out ISH for early and later-stage placode markers. Consistent with the analyses of the scRNA-seq data, *Edar* showed uniformly patterned expression in control embryos at E13.5 (Fig. 3e), and string-like structures in homozygous *Dkk4^tm1nullBaz^* littermates (Fig. 3f, red arrowheads), with regions in the flank skin lacking discrete expression (Fig. 3f, green arrowhead). *Edar* expression increased in maturing control placodes at E14.5 (Fig. 3g), whereas *Dkk4^tm1nullBaz^* littermates continued to show aberrant expression patterns including string-like structures and patches of high-level *Edar* transcripts (Fig. 3h, red arrowheads) adjacent to regions lacking discrete expression (Fig. 3h, green arrowhead). Quantitation of these data confirmed reduced numbers of discrete *Edar*-positive placode structures in non-flank skin and their absence in flank areas at E14.5 (Fig. 3i, j).

Similarly, loss of *Dkk4* in homozygous *Dkk4^tm1nullMill^* embryos caused aberrant expression of the early-stage placode marker *Bmp2*, with patches of high-level expression (Fig. 3l, red arrowhead) adjacent to skin with low or absent expression (Fig. 3l, green arrowhead) in E14.5 flank skin, and uniformly patterned expression in littermate controls (Fig. 3k). Section ISH revealed that *Fgf20*, which localizes to placodes and is essential for induction of the DC^7^, and the inhibitory Wnt co-receptor *Lrp4*^35^, were both diffusely expressed at low levels in E14.5 *Dkk4^tm1nullMill^* epidermis (Fig. 3n) unlike their discrete high-level expression in control placodes (Fig. 3m). By contrast with early-stage placode genes, the late-stage placode marker *Shh* showed loss of expression in E14.5 *Dkk4^tm1nullMill^* flank skin (Fig. 3o-r). *Shh* expression remained absent in mutant flank skin at E16.5 (Fig. 3s, t) consistent with delayed maturation of secondary hair follicle placodes.

Unlike mature hair placodes in E14.5 control embryos, which express KRT17 but not Ki67^5^ (Fig. 3u, w), mutant pre-placode-like structures, identified as broad patches of slightly thickened epidermis, lacked KRT17 expression and were positive for Ki67 (Fig. 3v, x, arrowheads).

Together, these data demonstrate that *Dkk4* is critical for correct specification and progression of keratinocyte populations during hair follicle placode formation and transition from early to mature placode status. Loss of *Dkk4* disrupts the expression of key patterning and signaling genes, prevents the Supplementary G1 cell cycle phase that characterizes placode formation, and stalls cellular differentiation trajectories necessary for normal follicle morphogenesis.

### Single-cell RNA sequencing reveals disrupted DC formation in *Dkk4* mutant flank skin

Sub-clustering of integrated dermal fibroblasts from E14.5 control and homozygous *Dkk4^tm1nullMill^* flank skin revealed multiple discrete populations (Supplementary Fig. 4a), including clusters marked by high *Lef1* and low *Dlx1* (DF-1, DF-2) (papillary dermis), and others enriched for *Dlk1* with reduced *Lef1* (DF-7, DF-8) (reticular dermis), reflecting fibroblast heterogeneity (Supplementary Fig. 4b). A distinct cluster expressing *Sox2* (Supplementary Fig. 4b, arrowhead) corresponded to the mature dermal condensate (DC), a specialized niche that is the precursor of the hair follicle dermal papilla and is essential for follicular morphogenesis^38, 39^.

Comparison of UMAP projections revealed a marked loss of the *Sox2*⁺ mature DC cluster in *Dkk4* mutants, indicating defective condensate specification (Fig. 4a, red arrowheads). In control samples, RNA velocity vectors mapped coherent trajectories from DF-1 fibroblasts toward both DF-2 and the DC cluster, consistent with normal lineage progression (Fig. 4b). By contrast, in mutant skin, velocity fields were redirected away from the DC fate and instead flowed predominantly from DF-1 to DF-2, suggesting a disruption in dermal progenitor commitment to the condensate lineage (Fig. 4b).

**Figure 4.**
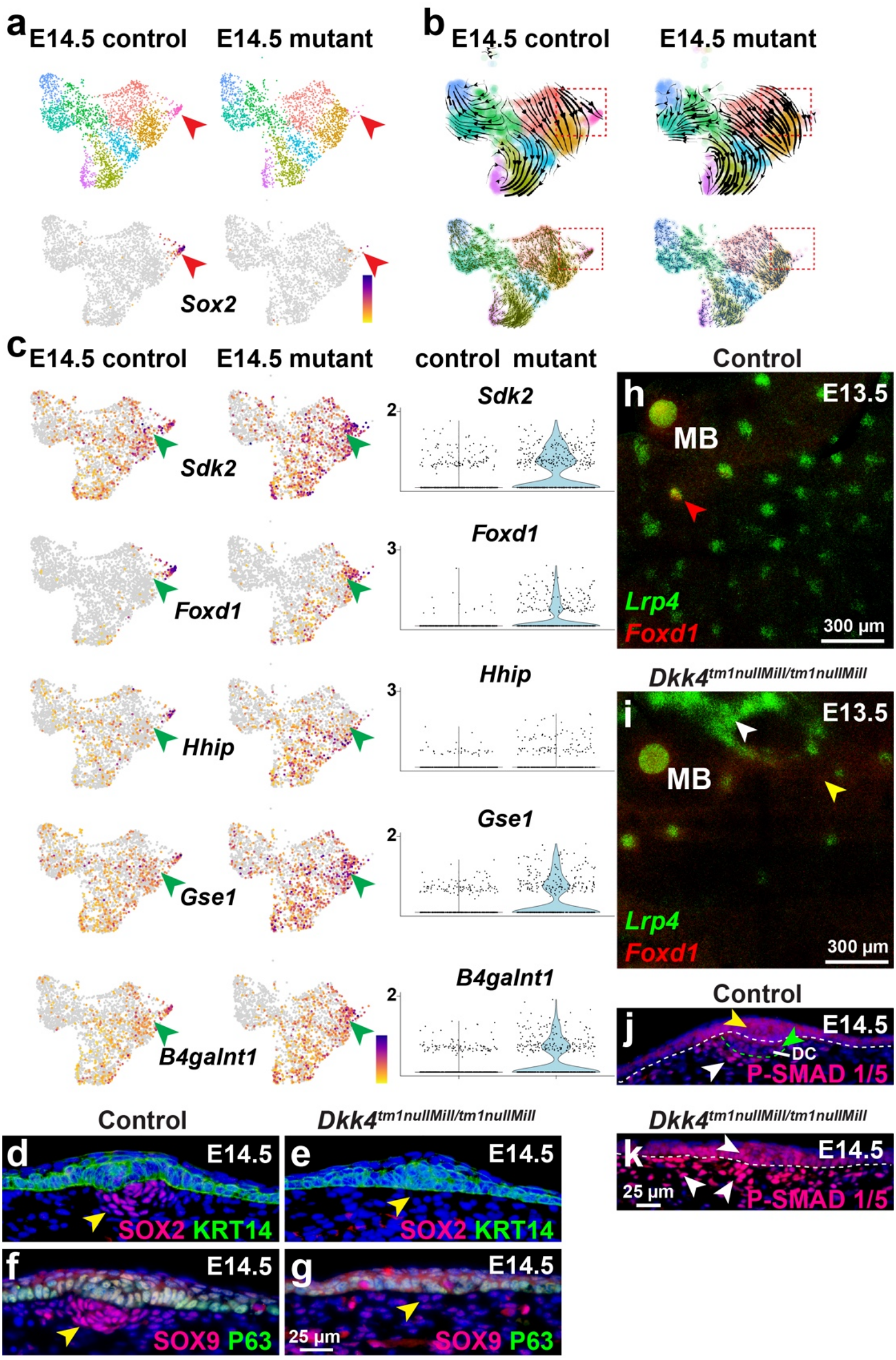
Single-cell RNA-seq analysis of dermal fibroblasts from E14.5 *Dkk4* control and mutant embryos reveals stalled DC formation. (a) UMAP plots of dermal fibroblasts from E14.5 control and *Dkk4* mutant samples. Red arrowheads indicate reduced DC populations in *Dkk4* mutants, defined by *Sox2* expression. (b) RNA velocity analysis of control and mutant dermal fibroblasts projected onto UMAP plots using the Dynamo package; arrows represent local average velocity, and red dashed boxes highlight altered trajectory streamlines and vectors in mutants, indicating failed progression from the pre-DC state to DC. (c) UMAP plots of selected pre-DC/DC marker genes in control and mutant samples. Ectopic expression of indicated genes outside of the defined DCs in mutants is highlighted with green arrowheads and further quantified by violin plots comparing expression within the DF-2 cluster between genotypes. (d - g) IF for SOX2 (d, e) and SOX9 (f, g) (arrowheads) confirms absence of DCs under regions of thickened epithelium in E14.5 *Dkk4* mutant flank skin. (h, i) Whole mount RNAscope reveals focal expression of the DC marker *Foxd1* under *Lrp4*-expressing developing placodes in E13.5 control flank skin (h, red arrowhead), and diffuse expression of *Lrp4* (i, white arrowhead) and *Foxd1* (i, yellow arrowhead) in *Dkk4* mutant flank skin. (j, k) In control E14.5 flank skin, p-SMAD1/5 is expressed at low levels in the epithelial placode (j, yellow arrowhead), is excluded from the DC (j, green arrowhead), and localizes to dermal cells immediately adjacent to the DC (j, white arrowhead); in *Dkk4* mutant flank skin, p-SMAD1/5 is elevated broadly in both epithelial and dermal cells (k, white arrowheads). N≥3 mice analyzed per genotype per experimental condition (d - k). MB, mammary bud.

Given that DF-2 represents key progenitor populations for DCs, we next examined transcriptional changes within this fibroblast subset. Consistent with an arrest in DC formation at the pre-DC stage, we found that *Sdk2*, a marker enriched in pre-DCs^39^, was upregulated in the pre-DC population in E14.5 *Dkk4* mutants (Fig. 4c, green arrowheads; Supplementary Fig. 4c). In line with this, *Foxd1*, *Hhip*, *Gse1*, and *B4galnt1,* which are expressed in both pre-DCs and DCs (DC-1/DC-2)^39^ in control E14.5 skin, were upregulated in the pre-DC cluster in *Dkk4* mutants (Fig. 4c, green arrowheads; Supplementary Fig. 4c). These findings suggest that in the absence of *Dkk4*, the transition from pre-DCs to mature condensates is stalled, leading to the accumulation of precursor-like states and failure to assemble a functional mesenchymal niche.

GO annotation of genes differentially expressed in mutant and control dermis revealed that this stalled transition was accompanied by dysregulated expression of signaling components. While there were no significant changes in the overall expression levels of *Axin2*, *Ctnnb1* and *Lef1* in mutant compared with control DF-2 cells (Supplementary Fig. 4c), detailed inspection of the UMAP analyses was consistent with failed formation of the mature DC (Supplementary Fig. 4d, black arrowheads) and revealed increased *Lef1* expression in a sub-population of DF-2 cells close to the DC (Supplementary Fig. 4d, green arrowheads). The Shh pathway components/modulators, *Gas1* and *Hhip* were also dysregulated in *Dkk4* mutants (Supplementary Fig. 4c). Like *Lef1*, BMP pathway downstream targets *Id1*, *Id2*, and *Id3* were upregulated in a defined dermal fibroblast population, close to the DC on the UMAP (Supplementary Fig. 4e, green arrowheads). *Id* genes encode dominant-negative inhibitors of basic helix-loop-helix (bHLH) transcription factors, and their elevated expression may maintain fibroblasts in a progenitor-like, undifferentiated state.

Absence of DC structures in mutant flank skin was validated by IF for the DC markers SOX2 (Fig. 4d, e) and SOX9 (Fig. 4f, g), and by RNAscope analysis for *Foxd1* (Fig 3q, r) which showed absence of expression in the dermis under thickened, pre-placode like regions of epidermis in E14.5 mutants. Reduced numbers of *Foxd1*^+^ DCs were also observed in mutant flank skin by whole mount RNAscope analysis at E13.5 (Fig. 4h, i). In line with this, whole mount analysis of the DC markers *Bmp3* and *Bmp4* revealed their reduced focal expression in the flank skin of E14.5 *Dkk4^tm1nullBaz^* and *Dkk4^tm1nullMill^* mutants, respectively (Supplementary Fig. 4k-n, green arrowheads). These data are consistent with loss of focal epithelial expression of *Fgf20* (Fig. 3m, n), which is required for clustering of underlying dermal cells to form a DC^6, 40^.

BMP signaling is a negative regulator of hair follicle development^41^. In control skin, the BMP effector phosphorylated (P)-SMAD1/5 localized to cells immediately surrounding the DC and was excluded from the DC and placode (Fig. 4j, white arrowhead). This is thought to be due in part to induction of the secreted factor CTGF by EDAR, which acts downstream of Wnt signaling and stabilizes the pre-pattern of Wnt activity^9, 41^. CTGF is a highly context-dependent inhibitor of BMP or Wnt signaling^42, 43^ and is proposed to act locally to suppress BMP activity in the hair follicle^41^. In *Dkk4* mutant flank skin, pSMAD1/5 was upregulated broadly in the epithelium and upper dermis (Fig. 4k, white arrowheads), consistent with patchy loss of focal *Edar* expression in mutant flank skin (Fig. 3e-j), downregulation of *Ccn2/Ctgf* (Supplementary Fig. 3f), and upregulation of the BMP target genes *Id1*, *Id2* and *Id3* observed in single cell analyses of placode and dermal fibroblast populations (Supplementary Fig. 3f, Supplementary Fig. 4e). Thus, enhanced BMP signaling may contribute to loss of primary placode development and failure of DC induction in mutant flank skin.

Together, these analyses demonstrate that loss of *Dkk4* leads to dysregulation of dermal Wnt and BMP signaling, reduced expression of mature DC markers, and failure to exit pre-DC progenitor states. Thus, epithelial *Dkk4* is critical for establishing and maintaining the DC.

### Expression of secreted Wnt inhibitors is upregulated in *Dkk4* mutant skin

Reduced formation of discrete mature placodes in *Dkk4* mutant flank skin suggested that compensatory upregulation of other Wnt inhibitors in the absence of *Dkk4* might contribute to aberrant patterning. To explore this possibility, we analyzed the E13.5 and E14.5 scRNA-seq data for expression of genes encoding secreted Wnt pathway inhibitors. These analyses revealed elevated expression of the Wnt pathway antagonists *Sostdc1*, *Igfbp4* and *Igfbp5* within the Basal-3 cluster adjacent to the placode population at E14.5 (Fig. 5a-d; Supplementary Fig. 3g). Analysis of dermal clusters at E14.5 revealed that the Wnt antagonists *Dkk1*, *Serpinf1* (*Pedf*), and *Igfbp4* were upregulated in the mutant DF-2 population (Fig. 5e, f; Supplementary Fig. 4c). Previous studies have shown that normally the expression of Wnt inhibitors such as *Dkk1* in upper dermal fibroblasts declines sharply as DCs begin to form^15, 30, 39^. scRNA-seq analyses indicated that expression of *Dkk2* was unchanged in mutant skin (not shown).

**Figure 5.**
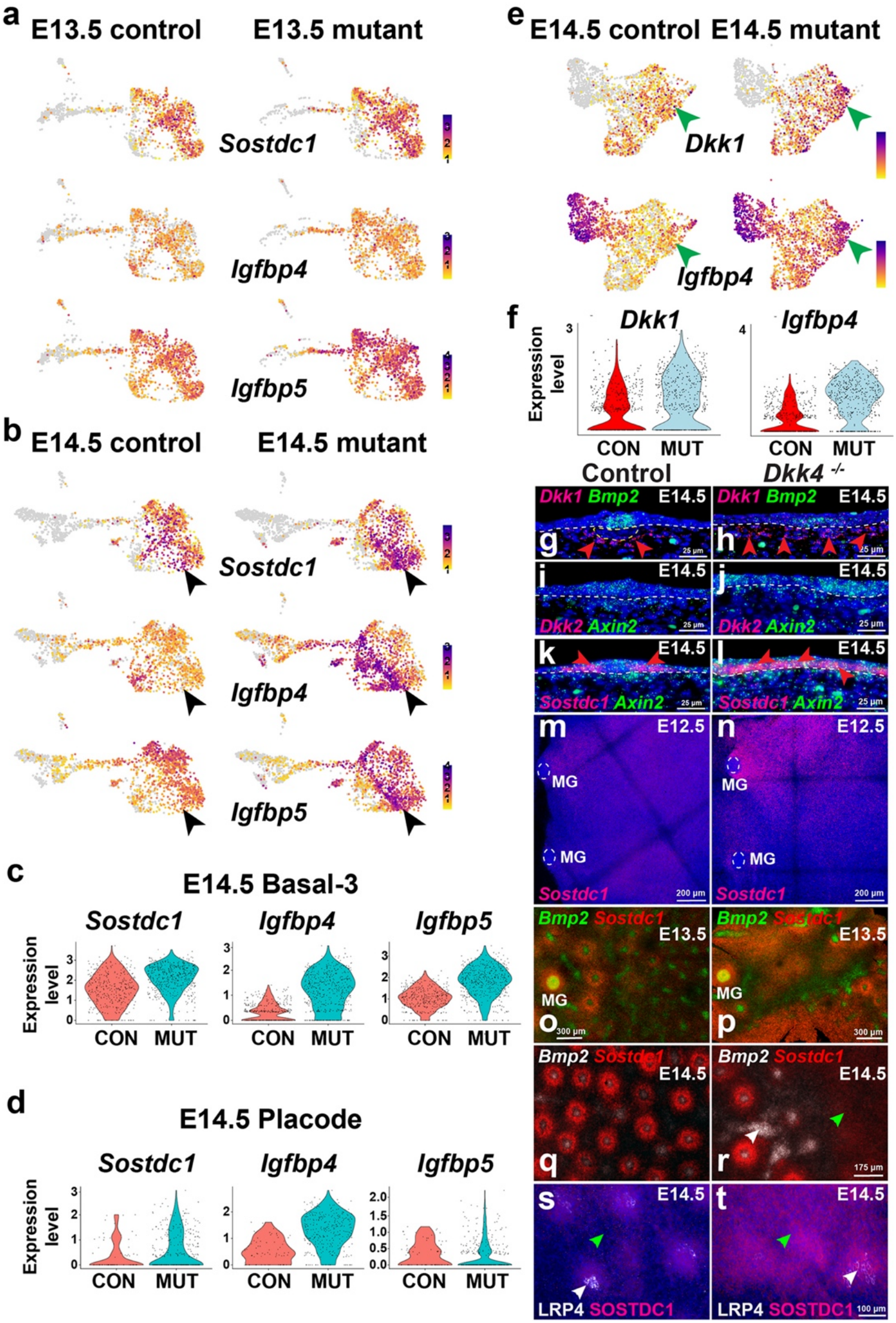
Secreted Wnt inhibitors are over-expressed in *Dkk4* mutant flank skin. (a, b) UMAP visualization of *Sostdc1*, *Igfbp4*, and *Igfbp5* in *Dkk4* mutant and control flank skin epithelial cells at E13.5 (a) and E14.5 (b). Note increased expression of all three genes outside the defined placode region in E14.5 mutants (arrowheads). (c, d) Violin plots comparing expression of *Sostdc1*, *Igfbp4*, and *Igfbp5* between control and mutant samples in Basal-3 (c) and placode (d) populations at E14.5. (e, f) UMAP (e) and violin plots (f) showing dysregulation of *Dkk1* and *Ifgbp4* within the DF-2 population in E14.5 *Dkk4* mutants. Note accumulation of *Dkk1* and *Igfbp4* transcripts in cells adjacent to the DC population in mutant dermis (e, arrowheads). (g, h) RNAscope assays confirm that *Dkk1* is expressed in dermal cells adjacent to the DC in E14.5 control flank skin and is expanded in *Dkk4* mutant flank skin dermis (red arrowheads). (i, j) *Dkk2* expression is absent in both control and *Dkk4* mutant flank skin, while *Axin2* shows expanded and enhanced expression in mutant epithelial cells. (k, l) *Sostdc1* is expressed in epithelial cells adjacent to hair follicle placodes in control flank skin and displays elevated and expanded expression in mutant flank skin epithelium (arrowheads). (m, n) Whole-mount RNAscope at E12.5 shows expanded *Sostdc1* expression adjacent to the mammary line in mutants. (o, p) Whole-mount RNAscope at E13.5 with *Bmp2* and *Sostdc1* probes reveals disrupted *Bmp2* and expanded *Sostdc1* expression in *Dkk4* mutants. (q, r) By E14.5, control flank skin exhibits well-patterned *Bmp2*^hi^ placodes surrounded by *Sostdc1*^hi^ cells, while *Dkk4* mutants show irregular, string-like *Bmp2*^hi^ pre-placode structures (white arrowhead) and broad *Sostdc1* expression in placode-deficient regions (green arrowhead). (s, t) Whole-mount IF confirms increased levels of SOSTDC1 protein (green arrowheads) in *Dkk4* mutant flank skin, particularly in areas lacking LRP4-positive placodes (placodes are marked by white arrowheads). MG, mammary gland. N≥3 mice were analyzed per genotype per experimental condition in (g - t).

Consistent with the scRNA-seq data, whole-mount ISH of E14.5 embryos revealed marked upregulation of *Dkk1* transcripts in *Dkk4* mutants compared to controls (Supplementary Fig. 5a-b’), while *Dkk2* expression remained unchanged in mutant torso skin (Supplementary Fig. 5c, d). RNAscope analysis of flank skin sections further revealed expanded *Dkk1* expression in mutant upper dermis (Fig. 5g, h, arrowheads) and absent expression of *Dkk2* in control and mutant skin (Fig. 5i, j). Upregulation of *Dkk1* likely reflects a negative feedback response to dysregulated Wnt activity, consistent with prior observations in β-catenin gain-of-function models^21^. Notably, RNAscope analysis of flank skin sections revealed highly upregulated *Sostdc1* expression in mutant flank skin epithelial cells (Fig. 5k, l, arrowheads).

### Upregulation of *Sostdc1* is regionally patterned in *Dkk4* mutant skin

To better understand the spatial and temporal dysregulation of *Sostdc1*, particularly considering the heterogeneous placode phenotypes in different skin regions, we performed whole-mount RNAscope across successive developmental stages. At E12.5, fluorescent RNAscope assays revealed dramatic expansion of the *Sostdc1* expression pattern along the mammary (milk) line in *Dkk4* mutants (Fig. 5m, n), supporting the potential functional relevance of scattered *Dkk4* expression observed near this region in wild-type embryos (Fig. 1b, c). Ectopic and increased *Sostdc1* expression persisted at E13.5 (Fig. 5o, p), where co-staining with the placode marker *Bmp2* showed disrupted *Sostdc1* expression patterns in regions lacking normal placode formation. *Sostdc1* and *Bmp2* expression were largely non-overlapping, with *Sostdc1* confined to inter-placodal regions (Fig. 5p). By E14.5, control skin displayed a regular array of *Bmp2*^hi^ placodes surrounded by *Sostdc1*^hi^ cells (Fig. 5q). In contrast, *Dkk4* mutant skin exhibited irregular, string-like *Bmp2*^hi^ pre-placode structures (Fig. 5r, white arrowhead) and expanded *Sostdc1* expression patterns in areas devoid of organized placodes (Fig. 5r, green arrowhead). Whole-mount IF revealed elevated SOSTDC1 protein levels in *Dkk4* mutant flank skin, particularly in regions lacking LRP4-positive placode structures, compared with controls (Fig. 5s, t).

### Integrative chromatin analysis reveals *Sostdc1* as a potential direct Wnt target

*Sostdc1* expression is controlled in part by BMP and SHH signaling pathways in a context-dependent manner^41, 44, 45^. As *Sostdc1* expression is upregulated by both β-catenin activation^21^ and *Dkk4* deletion, we hypothesized that it is also a direct Wnt target in embryonic skin. To test this, we reanalyzed published snRNA+snATAC data from E15.5 mouse embryonic skin^46^ (Supplementary Fig. 5e, f). Examination of chromatin accessibility profiles revealed an ATAC peak near the *Sostdc1* locus containing a predicted LEF1 binding motif (Supplementary Fig. 5g). Strikingly, this ATAC peak overlaps with LEF1, H3K27ac, and CTCF binding sites in postnatal hair follicle cell chromatin, analyzed by CUT&Tag^47^. Notably, additional nearby ATAC peaks harboring GLI1/GLI2 and SMAD4 binding motifs were predicted by Cicero analysis to interact with the LEF1 binding site (Supplementary Fig. 5g), indicating a complex and context-dependent regulatory landscape that integrates Wnt, SHH, and BMP inputs to fine-tune *Sostdc1* expression. In line with this, enhanced BMP signaling in *Dkk4* mutant epithelium (Fig. 4j, k) may contribute to *Sostdc1* upregulation.

### In silico modeling predicts that *Sostdc1* suppresses Wnt signaling in *Dkk4* mutant flank skin

To assess the potential effects of dysregulated Wnt inhibitor expression in *Dkk4* mutants, we performed CellChat analysis on the integrated single-cell transcriptomic dataset. As expected, information flow through the Hedgehog and FGF signaling pathways was reduced in *Dkk4* mutants (Fig. 6a). In line with increased expression of other secreted Wnt inhibitors in *Dkk4* mutant skin and loss of localized Wnt-activity^hi^ signaling foci, Wnt signaling flow was also decreased, particularly within the basal keratinocyte population (Fig. 6b), despite the anticipated increase in Wnt activity following *Dkk4* deletion. Importantly, the analysis revealed increased signaling through a SOSTDC1-mediated inhibitory Wnt axis, defined using custom ligand–receptor pairs (Fig. 6c), predicting the presence of negative feedback mechanisms engaged in response to disrupted Wnt patterning in the absence of *Dkk4*. In silico perturbation modeling from the Dynamo package—which simulates cell state transitions following gene perturbation based on RNA velocity and reconstructed vector fields—predicted that *Dkk4* suppression or *Sostdc1* activation would recapitulate the altered trajectory patterns seen in the mutants (Fig. 3d; Fig. 6d, e).

**Figure 6.**
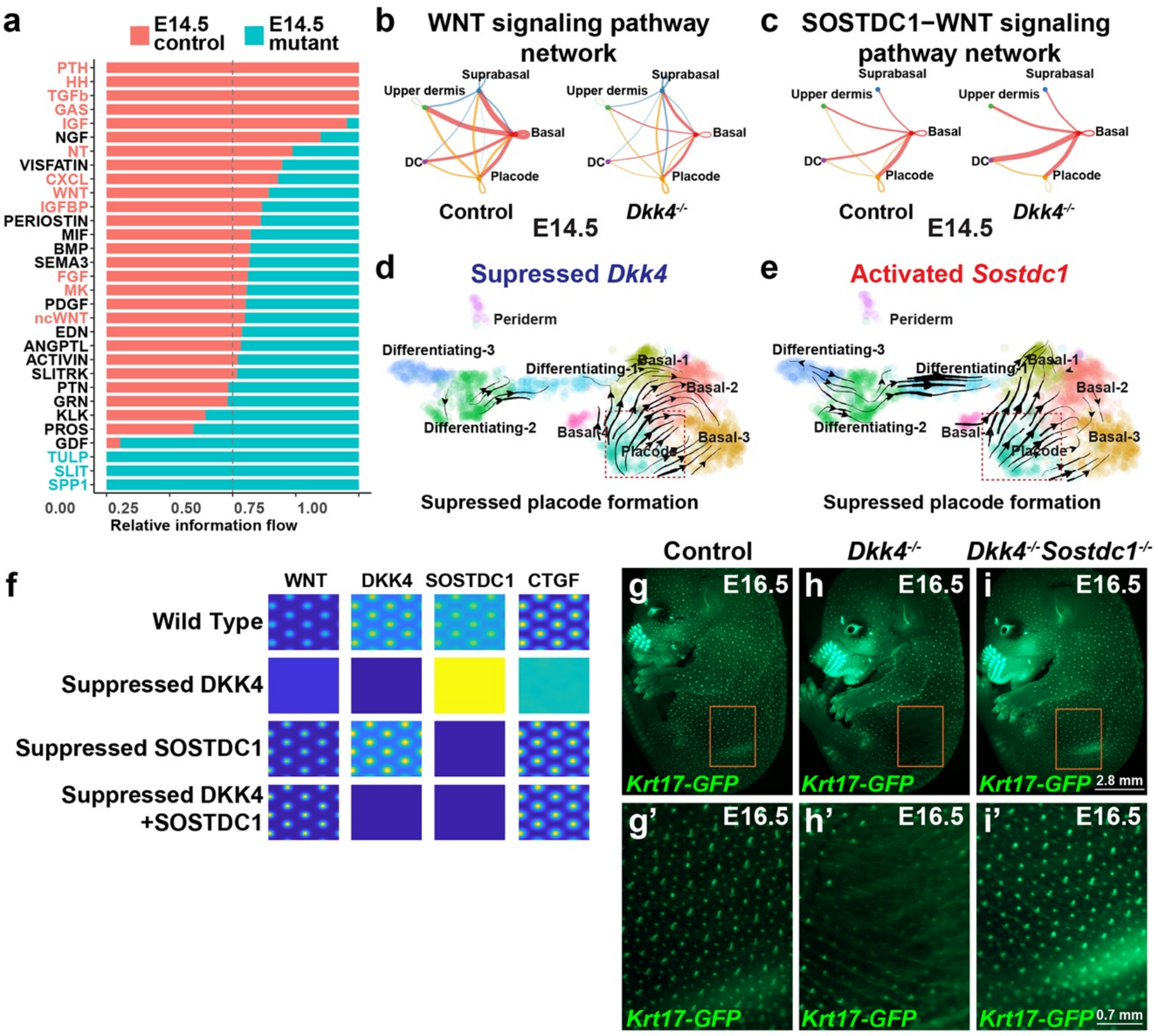
Co-deletion of *Sostdc1* restores placode patterning in *Dkk4*-null skin. (a) CellChat analysis of scRNA-seq data reveals reduced overall information flow in canonical Wnt, FGF, and Hedgehog pathways in E14.5 *Dkk4* mutant compared with littermate control flank skin. (b) Circle plot visualization of the canonical Wnt signaling network shows decreased activity in mutants. (c) A custom-defined SOSTDC1–Wnt network predicts enhanced inhibitory signaling via SOSTDC1 in the absence of *Dkk4*. (d, e) In silico perturbation analysis based on E14.5 control data predicts altered cell fate trajectories upon *Dkk4* loss (d) or *Sostdc1* activation (e), with streamline reorientation mimicking mutant dynamics shown in Fig. 3d. For control dynamics, please see Fig. 3d. (f) Reaction-diffusion model of the potential effects of DKK4 and SOSTDC1 Wnt inhibitors on placode formation in flank skin. Simulated concentrations are shown at steady state (*T* = 10^5^). The model is based on assumptions of local morphogen dynamics shown in Supplementary Figure 6a and further assumes that Wnt has the slowest effective diffusivity, and that additional Wnt inhibitors, here represented by CTGF, are present in the system. The simulation predicts that wild type patterning can be destroyed by suppression of DKK4, and that simultaneously suppressing SOSTDC1 will rescue it. (g - i’) Whole-mount fluorescence imaging of E16.5 *Krt17-GFP*, *Krt17-GFP Dkk4^−/−^*, and *Krt17-GFP Dkk4^−/−^ Sostdc1^−/−^* embryos shows that co-deletion of *Sostdc1* rescues hair follicle patterning defects caused by loss of *Dkk4*. Boxed regions in (g - i) are shown at higher magnification in (g’ - i’).

To model the potential effects of DKK4 and SOSTDC1 Wnt inhibitors on placode formation, we set up a simple reaction-diffusion model based on known molecular interactions in the Wnt/β-catenin pathway system. For simplicity, we considered a spatially uniform (homogeneous) steady state where the local morphogen dynamics are as shown in Supplementary Figure 6a. Using the assumptions that when DKK4 is suppressed, Wnt and SOSTDC1 both become expressed at higher levels, and assuming that additional Wnt inhibitors (here represented by CTGF) are present in the system, this model predicted that suppressing SOSTDC1 in the absence of DKK4 could restore a normal pattern of placode formation (Fig. 6f).

### Placode disruption in *Dkk4* mutants is mediated by *Sostdc1*

To functionally test in vivo the prediction from in silico analyses that elevated *Sostdc1* expression contributes to disrupted placode patterning in *Dkk4* mutants, we generated compound mutant mice lacking both *Dkk4* and *Sostdc1*. The mice were further crossed to mice carrying a *Krt17-GFP* transgene for ease of placode visualization. Strikingly, by contrast with the reduced number of GFP^+^ developing hair follicles in *Dkk4^−/−^* flank skin, *Dkk4^−/−^ Sostdc1^−/−^* double mutants displayed a complete rescue of the hair follicle pattern (Fig. 6g-i’; Supplementary Fig. 6b). As previously reported for *Sostdc1^−/−^* mutants^48^, placodes and hair germs were slightly larger in *Dkk4^−/−^ Sostdc1^−/−^* double mutants than in controls (Fig. 6g’, i’).

In line with rescue of hair follicle patterning in double mutants, whole mount ISH at E14.5 using probes for *Ctnnb1* and *Edar* revealed normal patterning of primary hair follicle placodes at E14.5, and both primary and secondary hair follicles at E16.5, in *Dkk4^+/−^ Sostdc1^+/+^* embryos (Supplementary Fig. 7a - b’; i - j’) and *Dkk4^+/−^ Sostdc1^−/−^* embryos (Supplementary Fig. 7c - d’; k - l’); and aberrant patterning in *Dkk4^−/−^ Sostdc1^+/−^* embryos (Supplementary Fig. 7e - f’; m - n’). The *Dkk4*-null phenotype was noticeably less severe in *Dkk4^−/−^ Sostdc1^+/−^* embryos compared with *Dkk4^−/−^* embryos that were wild-type for *Sostdc1*, suggesting partial rescue of patterning by co-deletion of one *Sostdc1* allele (Supplementary Fig. 7e - f’; m - n’). Patterning was completely restored in *Dkk4^−/−^ Sostdc1^−/−^* double mutants (Supplementary Fig. 7g - h’; o - p’).

Despite its expression in cells surrounding the DC, and unlike the effects of loss of *Dkk4*, deletion of *Dkk1* had no effect on primary hair follicle patterning (Supplementary 7q, r, s), suggesting that *Dkk1* may act redundantly with other inhibitor(s) in this context. Similarly, *Dkk2* deletion has no effect on primary hair follicle patterning^49^. By contrast with *Sostdc1* co-deletion, loss of *Dkk1* or *Dkk2* in *Dkk4* mutants failed to rescue placode defects (Supplementary Fig. 7q - u), indicating that *Sostdc1* upregulation plays a uniquely critical role in mediating the *Dkk4*-null phenotype.

Immunostaining for LEF1 protein at E14.5 showed reestablished focal nuclear expression and a characteristic honeycomb pattern in *Dkk4^−/−^ Sostdc1^−/−^* double mutants, indicating that spatial Wnt-activity^hi^/Wnt-activity^lo^ cell boundaries disrupted in *Dkk4* single mutants were restored in the double knockouts (Fig. 7a - c). RNAscope fluorescent assays demonstrated normalized focal expression of the key placode marker *Fgf20*, an epithelial signal essential for DC induction (Fig. 7a - f). Expression of the pre-DC marker *Foxd1* was also normalized in double mutants (Fig. 7g - i).

**Figure 7.**
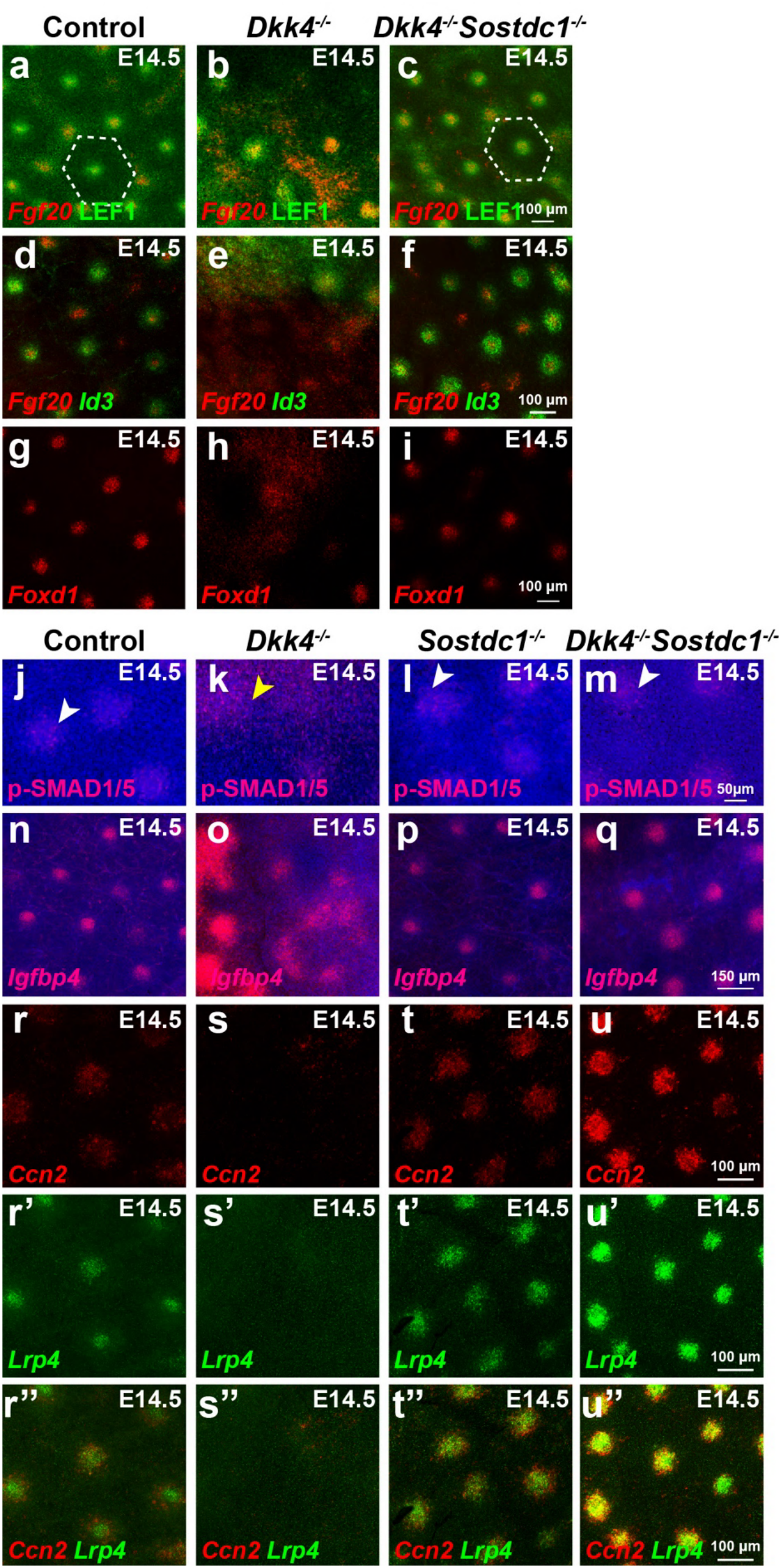
Co-deletion of *Sostdc1* restores expression of molecular placode and DC markers in *Dkk4*-null skin. (a - c) Dual whole-mount IF for LEF1 and RNAscope detection of *Fgf20* shows that *Sostdc1* co-deletion rescues Wnt activity patterning defects (indicated by dashed hexagons) and restores focal expression of *Fgf20*. (d - i) Whole mount RNAscope assays reveal restored focal expression of *Fgf20*, *Id3*, and the DC marker *Foxd1* in *Dkk4^−/−^ Sostdc1^−/−^* double mutants. (j - m) Whole-mount IF staining for p-SMAD1/5 shows restoration of BMP signaling gradients in double mutants (m, white arrowhead) compared to elevated levels and loss of focal expression in *Dkk4*-single mutants (k, yellow arrowhead). Note that deletion of *Sostdc1* alone does not alter the levels or focal expression of p-SMAD1/5 (j, l, white arrowheads). (n - q) Elevated levels and loss of focal expression of *Igfbp4* in *Dkk4^−/−^* mutants are restored by co-deletion of *Sostdc1*, indicating that elevated *Igfbp4* is secondary to increased *Sostdc1* expression. (r - u’’) Whole-mount RNAscope with *Lrp4* and *Ccn2 (Ctgf)* probes shows that *Sostdc1* co-deletion restores focal expression of *Lrp4* and *Ccn2* in flank skin placodes. Both genes are markedly upregulated in the rescued double mutant placodes (u, u’, u”) compared with their expression in control flank skin (r, r’, r”), suggesting activation of compensatory pathways that support placode patterning. N≥3 mice were analyzed per genotype per experimental condition.

Focal expression of the BMP target gene *Id3* was rescued by *Sostdc1* deletion in *Dkk4^−/−^* mice (Fig. 7d - f), suggesting that BMP signaling was normalized. Confirming this, whole mount IF for the BMP effector p-SMAD1/5 demonstrated restoration of its normal pattern in *Dkk4^−/−^ Sostdc1^−/−^* double mutant flank skin (Fig. 7j - m). Notably, unlike loss of *Dkk4* (Fig. 7j, k, arrowheads), homozygous deletion of *Sostdc1* alone had no effect on p-SMAD1/5 expression compared with controls (Fig. 7j, l, arrowheads), indicating that SOSTDC1 does not function primarily as a BMP inhibitor in this context.

Expression *of Igfbp4*, a Wnt and IGF antagonist elevated in *Dkk4* mutants, was also restored to its normal pattern in double knockout skin (Fig. 7n - q), indicating that dysregulation of *Igfbp4* is a secondary consequence of increased *Sostdc1* expression.

Together, these findings demonstrate that *Sostdc1* upregulation is a major cause of placode patterning defects in *Dkk4* mutants, and that its genetic removal in *Dkk4* mutants is sufficient to restore the Wnt, FGF, and BMP signaling landscapes required for normal hair placode induction.

### A CTGF-LRP4 axis may compensate for loss of *Dkk4* and *Sostdc1* to permit placode patterning

While our data reveal a key role for DKK4 in a Turing-type mechanism that governs hair follicle placode patterning, our results also demonstrate that patterning can occur normally in the absence of both DKK4 and SOSTDC1, suggesting the existence of compensatory reaction-diffusion mechanisms. To identify possible compensatory mechanisms, we investigated the expression of additional inhibitory factors that we identified as being enriched in placodes in our scRNA-seq data. We focused specifically on *Ccn2* (*Ctgf*), because it encodes a secreted modulator that has context dependent Wnt as well as BMP inhibitory activity^43, 50^, and *Lrp4*, encoding a Wnt-inhibitory transmembrane protein that is known to interact directly with CTGF^51^. Interestingly, expression of both genes was markedly upregulated in the placodes of *Dkk4^−/−^ Sostdc1^−/−^* double mutants compared with control and *Sostdc1^−/−^* embryos (Fig. 7r - u’’), suggesting that CCN2-LRP4 interactions may contribute to placode patterning in the absence of *Dkk4* and *Sostdc1*.

In summary, our data identify *Dkk4* as a key inhibitor that functions to establish the boundaries between Wnt-activity^hi^ and Wnt-activity^lo^ cells to permit formation of discrete placodes, and reveal the existence of a compensatory mechanism that can pattern primary placodes in the absence of *Dkk4* and *Sostdc1* (Fig. 8).

**Figure 8.**
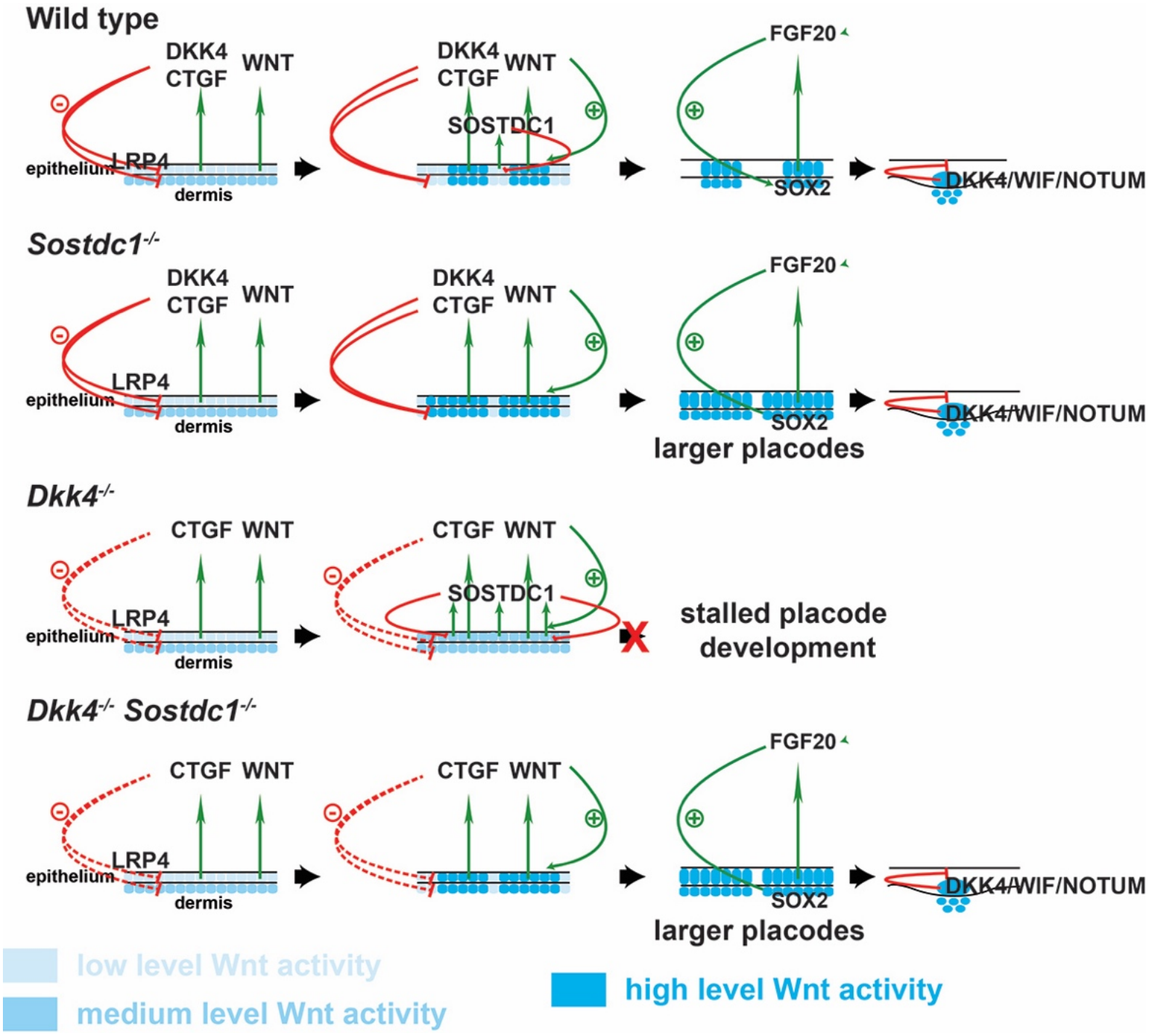
Model for the interactions of Wnt and key secreted inhibitors in primary hair follicle patterning. In the wild-type condition (*Dkk4^+/+^ Sostdc1^+/+^*), Wnt is broadly activated at low/medium levels in the epithelium and upper dermis and induces expression of *Ctnnb1* in epithelial cells, amplifying cell-autonomous Wnt signaling, while simultaneously activating expression of secreted inhibitors including DKK4, which act stochastically to block Wnt signaling in neighboring cells, gradually setting up a pattern of high Wnt spots in the epithelium. High localized Wnt activity induces *Fgf20* which promotes clustering of dermal cells to form the SOX2^+^ DC, which further signals to the epithelium to stabilize placodes. *Sostdc1*, induced in extra-placode cells with medium Wnt activity, functions to limit placode size, which is slightly enlarged in *Sostdc1^−/−^* skin. Absence of *Dkk4* disrupts the establishment of Wnt-activity^hi^ foci resulting in formation of string-like structures. In epithelium adjacent to the mammary line, SOSTDC1 production is massively increased in the absence of *Dkk4*, blocking formation of Wnt-activity^hi^ foci in adjacent flank skin. Co-deletion of *Sostdc1* in *Dkk4^−/−^ Sostdc1^−/−^* mice removes blanket inhibition of Wnt in flank skin and restores establishment of discrete Wnt-activity^hi^ foci throughout the skin, suggesting the existence of a compensatory mechanism that allows for primary hair follicle patterning in the absence of DKK4 and SOSTDC1. Upregulation of CTGF and LRP4 in rescued *Dkk4^−/−^ Sostdc1^−/−^* placodes compared with wild-type placodes, together with CTGF’s Wnt inhibitory functions and known CTGF-LRP4 interactions in other systems, suggests these factors as possible compensatory regulators of primary hair follicle patterning. Green arrows indicate activation; red lines indicate repression; dashed lines indicate suggested functions of other inhibitors such as CTGF.

## Discussion

Embryonic hair follicle development is orchestrated through a finely tuned interplay between signaling pathways. Canonical Wnt signaling is a key pathway that drives placode specification^10, 22^. A reaction–diffusion Turing model involving interplay and feedback regulation between long-range Wnt inhibitors and short-range Wnt activators has been proposed to pattern hair placode initiation. However, deletion of individual Wnt ligands (activators) or antagonists (inhibitors) in laboratory mice has generally not resulted in dramatic defects in placode formation^23, 48, 49, 52, 53^. For instance, forced expression of *Dkk2* reduces hair follicle placode density^23^; however, its genetic deletion has no effect on primary placode patterning in hairy skin regions^49^. The molecular mechanisms, and the identities of individual activators and inhibitors, that regulate spatial restriction and temporal regulation of Wnt activity in hair follicle placode formation were therefore largely unknown.

Through combined analysis of integrated single-cell RNA-seq datasets from embryonic (E13.5) through postnatal (P0) dorsal skin and ISH assays, we found that *Dkk4* is robustly expressed in early placodes during the three sequential waves of follicle formation in embryonic mouse skin, but declines progressively over time, suggesting a temporally restricted window of activity. Using dual RNAscope ISH and IF staining, we detected secreted DKK4 protein beyond the cells expressing *Dkk4* RNA, confirming its potential as a long-range Wnt inhibitor in a reaction–diffusion system. This observation is consistent with the established role of DKK4 in patterning coat color in cats^54^.

Through the analysis of two independent *Dkk4* knockout animal models, we discovered that deletion of *Dkk4* disrupts primary placode spacing and maturation, leading to fused placodes and string-like structures in many skin regions. This pattern is predicted to occur following loss of a secreted negative feedback inhibitor in the Turing model and identifies DKK4 as a critical inhibitor in this system.

Although their maturation was delayed, secondary hair follicles were formed in *Dkk4* mutant embryos, including in flank skin, and development of tertiary hair follicles was unaffected. Thus, secondary and tertiary hair follicles can form independently of primary follicles. These findings are in line with decreased *Dkk4* expression in later waves of hair follicle development and suggest the existence of other inhibitors responsible for patterning later-developing follicles. Comparison of gene expression in placodes from different waves of hair follicle formation in wild-type embryos revealed dynamic regulation of additional secreted Wnt antagonists. In particular, Notum was barely detectable in placodes for the first wave of hair formation, but its expression was significantly upregulated in placodes for later waves. Functional redundancy of DKK4 with Notum may explain why patterning of secondary and tertiary hair follicles could still be established in *Dkk4*-null embryos, albeit with a delay in secondary hair follicle placode maturation.

Unexpectedly, we observed stalled formation of primary hair follicle placodes and DCs in flank skin lacking *Dkk4*, accompanied by highly elevated local expression of other secreted inhibitors, including *Sostdc1*, a dual Wnt and BMP antagonist^55^, and *Dkk1*. This phenotype resembled that of epidermal β-catenin overexpression, in which excess Wnt signaling induces *Sostdc1* and *Dkk1* gene expression^21^. Deletion of *Sostdc1* alone causes a slight elevation in Wnt signaling and enlargement of primary hair follicle placodes^48^; however, *Sostdc1* deletion failed to impact BMP signaling (Fig. 7j, l) indicating that SOSTDC1 acts primarily as a Wnt antagonist rather than a BMP antagonist in primary hair follicle development. In line with this, overexpression of *Sostdc1* suppresses Wnt-dependent hair follicle placode formation^35^.

*Dkk1* is a well-established Wnt direct target^56^, but whether *Sostdc1* is regulated by Wnt signaling was unclear. By combined single-cell multi-omics (scRNA-seq+scATAC-seq) and CUT&Tag analysis, we found that a regulatory open chromatin region near the *Sostdc1* locus exhibits a LEF1-binding motif and overlaps with sites of LEF1 binding and H3K27ac localization, providing a molecular explanation for *Sostdc1* upregulation in *Dkk4*-null skin.

In silico modeling predicted that the marked upregulation of *Sostdc1* in *Dkk4*-null flank skin could account for the observed region-specific loss of placodes. In line with this, co-deletion of *Sostdc1* rescued placode formation in flank skin, confirming that its dysregulation in the absence of DKK4 was the major contributor to failure of placode formation.

Rescue of placode patterning in the absence of both DKK4 and SOSTDC1 suggested the existence of compensatory patterning mechanisms. The Wnt and BMP modulator CTGF^41, 43, 44, 5^, and the inhibitory Wnt receptor LRP4, which interacts directly with CTGF^51^, were both markedly upregulated in the rescued *Dkk4*/*Sostdc1* double mutant hair follicle placodes, making these factors strong candidates as backup patterning regulators.

Taken together, our data indicate that the integrity of hair placode initiation depends not only on the presence of Wnt inhibitors, but on their proper dosage and distribution. Consistent with these observations, placode formation is not blocked in epidermal β-catenin–stabilized skin^21^, in which signaling is constitutively activated downstream of the membrane localized Wnt co-receptors that are the sites of action of SOSTDC1 and DKK4.

In summary, our findings reveal that while patterning of primary hair follicles utilizes a Turing-type mechanism involving competing Wnt ligands and negative feedback secreted inhibitors, it is also influenced by neighboring developmental fields, including the mammary line, and can be compensated by backup mechanisms that operate in the absence of the primary drivers. Our data further reveal developmental stage- and hair follicle type-specific patterning mechanisms that function independently of primary hair follicles.

In addition to DKK4’s role in murine primary hair follicle patterning elucidated here, secreted Wnt inhibitors are critical for generating species-specific patterns of hair follicle development and pigmentation^25, 49, 54, 57^. These observations suggest that evolutionary changes in the levels and expression patterns of secreted Wnt inhibitors have played a major role in generating hair growth and pigmentation diversity among mammalian species.

## Methods

### Mouse models

All mice used in this study were maintained on a mixed strain background except for *Dkk4^tm1nullBaz^* which was generated and maintained on an FVB/NRj background. Mice of both sexes were analyzed in all experiments, and no sex-based differences were noted. Up to five mice were maintained per cage in specific pathogen-free barrier facilities using standard rodent laboratory chow. All animal experiments were conducted under protocols approved by the IACUC committee of the Icahn School of Medicine at Mount Sinai or the University of Michigan, or the Landesamt für Natur, Umwelt, und Verbraucherschutz Nordrhein-Westfalen (LANUV), Germany.

*Dkk4^tm1nullMill^* mice were generated via homologous recombination in embryonic stem (ES) cells. A *Dkk4* targeting vector was constructed by replacing exons 2, 3, and 4 of *Dkk4 gene* with a PGK-NEO cassette, flanked by 5’ and 3’ homologous sequences and the thymidine kinase gene for double selection. The final targeting vector was linearized before the transfection of ES cells. Transfected R1 ES cells were subjected to G418 and ganciclovir double selection. Positive ES cell clones showing site-specific homologous recombination were confirmed by Southern blot analysis. Confirmed ES cell lines were injected into blastocysts to generate chimeric mice. Male chimeras were bred with C57Bl/6J females to generate mice carrying the *Dkk4* mutation and *Dkk4* heterozygous offspring were interbred to obtain *Dkk4* null mice.

*Dkk4^tm1nullBaz^* mice were generated using CRISPR/Cas9-mediated *Dkk4* gene-editing by the CECAD in vivo Research Facility (ivRF, Branko Zevnik) using pronuclear microinjection of the gRNA (5′-AGAGTGACTGAGGATGGTAC −3′, Integrated DNA Technologies), and Cas9 protein into fertilized zygotes of FVB/NRj mice^58^.

The following additional mouse lines were utilized: *Krt17-EGFP^#Cou^* (Jackson Laboratory, #*023965*), *NF-κB-GFP*^59^, *Dkk2^−/−^* (JAX:030130), *Dkk1^−/−^*^60^, and *Sostdc1^lacZ^* ^61^. Mice were genotyped by PCR of tail biopsy DNA. Primer sequences for genotyping *Dkk4* lines are provided in Supplementary Table 1.

### RNAscope in situ hybridization

For whole-mount RNA ISH with digoxigenin-labelled probes, control and mutant embryos were fixed in 4% paraformaldehyde (PFA) overnight at 4 °C and incubated with 0.5-1 μg digoxigenin-labelled riboprobes in 1 ml hybridization buffer at 70 °C for 12-15 hours. Embryos were then washed in 2x SSC buffer and DIG Wash and Block Buffer (Roche) and incubated with anti-digoxigenin alkaline phosphatase (Roche, 1:3000) at 4 °C overnight. After 48 h of washing with 0.1% Triton in PBS (phosphate buffered saline) (PBST), the embryos were incubated with BM purple solution (Roche) to detect signals. Reactions were stopped by replacing BM purple solution with 5mm EDTA and 10 mM Tris-HCL buffer. Embryos were fixed with 4% PFA and stored in methanol.

ISH on paraffin or frozen tissue sections was performed with RNAscope Multiplex Fluorescent Detection Kit v2 (ACDBio, 323110) according to the manufacturer’s manual using the following probes: Mm-Dkk4-C1 (ACD 404851), Mm-Bmp2-C2 (ACD 406661-C2), Mm-Foxd1-C1 (ACD 495501), Mm-Lrp4-C3 (ACD 822721-C3),Mm-Axin2-C2 (ACD 400331-C2), Mm-Shh-C2 (ACD 314361-C2), Mm-Fgf20-C1 (ACD 526391), Mm-Sostdc1-C1 (ACD 313151), Mm-Dkk1-C1 (ACD 402521), Mm-Dkk2-C1 (ACD 404841), Mm-Id3-C2 (ACD 445881),Mm-Ccn2-C2 (ACD 314541-C2), Mm-Igfbp4-C3 (ACD 425711-C3). Probe channels were matched with HRP-C1–3 reagents and the following TSA fluorophores were used in TSA buffer to detect signals: fluorescein (Biotium Fluorescein Tyramide), 555 (Biotium, Cyanine 555 Tyramide), Cy5 (Vector Laboratories AZDYE 647 Tyramide).

For whole mount RNA ISH with RNAscope probes, control and mutant embryos were fixed in 2% PFA for 4 hours at 4 °C and stored in methanol at −20 °C. Dissected skin tissues were incubated with 3% H_2_O_2_ and 5% DMSO in 100% methanol for 2 hours and switched to 0.5% Triton X-100 in 1xPBS for another 2 hours before hybridization. Tissues were incubated with probes at 40 °C overnight. The remaining steps were like regular RNAscope assays except that washing and incubation times were doubled for each step.

Combined RNAscope whole mount ISH with IF assays were performed as previously described^62^. Briefly, skin tissues were micro-dissected from fixed embryos, and RNAscope whole mount assays performed as described above. The tissues were blocked with 10% Donkey serum in 0.1% PBS tween-20 and incubated with primary antibodies, followed by incubation with Alexa Fluor-labelled secondary antibodies (Thermo Fisher Scientific). Tissues were embedded in ProLong Gold Antifade mounting medium and scanned with a Leica Microsystems DM5500B microscope or Leica SP8 confocal microscope.

### Immunofluorescence assays

IF assays on paraffin sections were performed as previously described^63^. For whole-mount IF staining, skin tissues were micro-dissected from fixed embryos, washed with 1xPBS, incubated with 5% DMSO in 1xPBS for 30 minutes, and then transferred to 0.5% Triton X-100 in 1× PBS for 1 hour prior to blocking and antibody incubation steps. The following antibodies were used: Goat anti-DKK4 (R&D systems # AF3105-SP, 1:100); Rat monoclonal anti-Ki-67 (eBioscience #13-5689-82, 1:200); Rabbit anti-SOX9 (EMD Millipore # AB5535,1:200); Rabbit anti-SOX2 (EMD Millipore # B5603, 1:100); Rabbit anti-KRT17 (Cell Signaling #4543T, 1:200); Mouse anti-LRP4 (BioLegend #832201,1:100); Rabbit anti-SOSTDC1(Abcam #ab99340, 1:200); Rabbit anti-LEF1 (Cell Signaling #2230T,1:200); Rabbit anti-CDH1 (Cell Signaling #3195T, 1:200); Mouse anti-P63: (purified in-house from the corresponding hybridoma cell line obtained from ATCC (PTA-6626). 1:2000); Rabbit anti-p-SMAD 1/5 (Cell Signaling #9516S, 1:100); Mouse anti-beta-catenin (Sigma#c7207, 1:500); Rabbit anti-beta-catenin (Novas Biologics#NBP1-32239); Rabbit anti-LHX2 (Sigma-Aldrich #ABE1402, 1:1000); Rat anti-SOX2 (Invitrogen # 14-9811-82, 1:1000); Donkey anti-Rabbit IgG Secondary Antibody, Alexa Fluor 555 (Invitrogen #A-31572, 1:1000); Donkey anti-Chicken IgY Secondary Antibody, Alexa Fluor 488 (Invitrogen #A-78948, 1:1000); Donkey anti-Goat IgG Secondary Antibody, Alexa Fluor 488 (Invitrogen #A-11055, 1:1000); Donkey anti-Mouse IgG Secondary Antibody, Alexa Fluor 488 (Invitrogen #A-21202, 1:1000); Streptavidin Fluorescein (Vector Laboratories #SA-5001, 1:500, RRID AB_2336462); Goat anti-Rabbit IgG Secondary Antibody, Alexa Fluor 488 (Invitrogen # A-11034, 1:1000); Goat anti-Rat IgG Secondary Antibody, Alexa Fluor 568 (Invitrogen # A-11077, 1:1000).

### Alkaline Phosphatase Staining

Whole-mount alkaline phosphatase staining of mouse embryos was performed as previously described^64^.

### Proximity ligation assays

PLA using OCT embedded cryosections was carried out as previously described^52^ using the Duolink® In Situ PLA kit (Sigma-Aldrich). For whole-mount PLA, embryonic skin tissues were micro-dissected, fixed in 2% PFA for 30 minutes, washed with 1× PBS, incubated in 5% DMSO in 1× PBS for 30 minutes, and then treated with 0.2% Triton X-100 in 1× PBS for 30 minutes. All subsequent steps were performed according to the manufacturer’s instructions, with incubation times doubled at each step relative to the protocol for section-based PLA. For PLA assays with primary antibodies generated in mouse, M.O.M blocking reagent (Vector Laboratories # MKB-2213-1) was used according to the manufacturer’s manual.

### scRNA-seq

To prepare single cell suspensions for single-cell RNA sequencing, full thickness embryonic flank skin was micro-dissected from littermate control and mutant E13.5 and E14.5 embryos. For embryos at E14.5, whole skin was incubated with 0.25 % trypsin/EDTA (Gibco, Life Technologies) solution at 37 °C for 25 minutes. Tissues were dissociated into single cell suspensions by pipetting up and down 10 times. For embryonic epidermis at E13.5, flank skin was treated with a 2:1 mixture of 2.5% Trypsin (without EDTA) (Thermo-Fisher Scientific) and filtered 8% Pancreatin (Sigma-Aldrich) for 30 min at RT, after which the epidermis and dermis were separated under a stereo-microscope (Leica M165)^65^. The epidermis was then incubated in TrypLE (Thermo-Fisher Scientific) for 5 min at 37°C. The cells were singularized by gentle pipetting. The cell suspensions were filtered through a 40 μm cell strainer (BD Falcon, BD Biosciences, San Jose, CA, USA) to remove clumps or debris prior to single cell library construction. For the E14.5 timepoint, three control or three mutant skin samples were respectively pooled together for single cell analysis. For the E13.5 timepoint, epidermis from both sides of one control and one mutant embryo were used. Cells were processed using the Chromium 3’ Gene Expression V3.1 Kit (10X Genomics, Pleasanton, CA) according to the manufacturer’s guidelines. An estimated 10,000 cells were loaded onto each channel with a targeted cell recovery of 6000 cells/sample. Captured mRNA underwent reverse transcription followed by cDNA amplification and fragmenting, end-repair, poly A-tailing, adapter ligation, and 10X-specific sample indexing following the manufacturer’s protocol. Libraries were quantified using Tapestation (Agilent) and QuBit (Thermofisher) analysis. Libraries were sequenced in paired end mode on a NovaSeq instrument (Illumina, San Diego, CA) targeting a depth of 50,000-100,000 reads per cell. Sequencing data were aligned and quantified using the Cell Ranger Software Suite (10x Genomics, 3.1.0 and 6.1.2) against the provided sample reference genome (mm10).

### Analysis of scRNA-seq data

Analyses of E13.5 and E14.5 control and *Dkk4* mutant single-cell RNA-seq datasets were performed in R (R 4.2.3, RStudio 2023.03.0). For each sample, only high-quality nuclei (defined as < 5% (E14.5) or <15% (E13.5) mitochondrial UMI counts, > 200 and < 5000 expressed genes) were used for downstream analysis. The CellCycleScoring function of Seurat was applied to mitigate the effects of cell cycle heterogeneity in the datasets. The four datasets were integrated with Seurat using SCTransform pipeline^66, 67^. RNA assays from the integrated datasets were normalized with “LogNormalize” by a scale factor (10,000). Featureplot images were generated with scCustomize package (https://samuel-marsh.github.io/scCustomize/). For Violin plots, y-axis was plotted against the log normalized data from the data slot of the Seurat object. Genes with padj<0.01 and |Log_2_FC|>0.3 were considered DEGs and were subjected to gene ontology analysis with Metascape^68^. Volcano plots were generated using EnhancedVolcano (v1.14.0).

For RNA velocity analyses, BAM files were processed using Velocyto^69^ (v0.6)’s run10x function with default parameters, resulting in loom files that contained counts of unspliced and spliced mRNAs. The loom files were merged with the h5ad files, and preprocessed with scVelo^70^ (v0.3), and RNA velocity analyses were performed using dynamo package^71^.

CellChat^72^ (v2.1.2) was used to analyze cell-cell communications among DC, upper dermis (DC-1 and DC-2), placode, basal, and suprabasal cells. Briefly, the normalized counts were loaded into CellChat and preprocessed with default parameters. Secreted signaling pathways were selected to establish the ligand-receptor interaction database. To visualize the interactions between SOSTDC1 and LRPs, updateCellChatDB function from CellChat package was used to add custom ligand-receptor interactions into the CellChat database. Communication probability was calculated with the following setting “type=truncatedMean, trim = 0.2”. All downstream CellChat analyses were performed with standard parameters.

Publicly available single-cell RNA-seq datasets from E13.5 (GSM5949432), E14.5 (GSM5949434), E15.5 (GSM5949438), E16.5 (GSM4674900), and P0 (GSM3781646) mouse skin were integrated using the Seurat SCTransform (SCT) pipeline, with cell cycle effects regressed out prior to integration.

### Reanalysis of multimodal snRNA-seq and snATAC-seq data

E15.5 skin multimodal snRNA-seq and snATAC-seq data (GSE291330) were reanalyzed with Seurat WNN pipeline, with cell cycle effects regressed out prior to integration. ATAC Peaks were called with Macs2. Cicero^73^ for Monocle 3 was used to identify cis-co-accessible networks. CoveragePlot from Signac^74^ was used to plot the ATAC profiles around the *Sostdc1* gene locus and the plot was aligned with CUT&Tag dataset (GSE212824). CUT&Tag peaks were confirmed with SEACR^75^ after converting BigWig to BEDGraph with bigWigToBedGraph. Binding motifs for LEF1, GLI1/2, SMAD4 in the ATAC peaks were identified using JASPAR2024 from UCSC Genome Browser utilities.

### Reaction-Diffusion Model of Wnt/DKK4/SOSTDC1 signaling

We generated a simple reaction-diffusion model based on known molecular interactions in the Wnt/β-catenin pathway system. For simplicity, we considered a system with the local morphogen dynamics given by the interactions shown in Supplementary Figure 6a. Gene expression and signaling molecules were combined as a single quantity in the model, resolving only the tissue-level patterning in the epithelium. The expression and signaling activity of Wnt was labeled by *W*; that for DKK4 by *D*; and that for SOSTDC1 by *S*. We also assumed that a compensatory CTGF-driven inhibitory system, which we labeled as *C*, is activated by and inhibits Wnt. We assumed that each morphogen concentration diffuses at rates of *δ_w_*, *δ_d_*, *δ_s_*, and *δ_c_* respectively. We made use of a modified (nondimensionalized) Gierer-Meinhardt model with saturation, which takes the form:

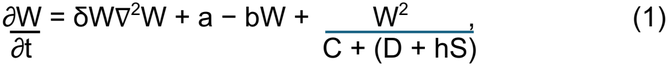

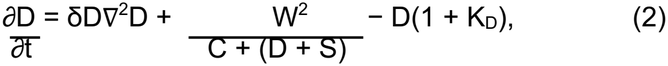

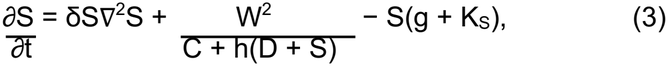

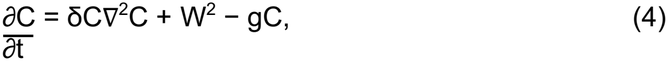

where *a*, *b*, *g*, *h*, *K_D_*, and *K_S_* are constants. While the model has been nondimensionalized, we can interpret *a* as basal production of Wnt; *b* and *g* as background degradation rates; and *h* as a factor scaling the inhibitory contributions of DKK4 and SOSTDC1. *K_d_* and *K_s_* represent complete suppression of DKK and SOSTDC1 respectively. For simplicity we considered this model on a square domain of side length *L* and considered periodic boundary conditions. We also assumed a nondimensionalization of the system that sets δ_w_ = 1, leaving all other parameters free to vary. We assumed that Wnt has the slowest effective diffusivity and so considered δ_d_ = δ_s_= δ_c_ > 1. Simulations, shown in Fig. 6f, showed that the wild type patterning can be destroyed by suppression of DKK4, and that simultaneously suppressing SOSTDC1 will rescue it. Suppression of SOSTDC1 by itself has minimal impact on the flank region patterning, except that the spots are slightly larger.

### Statistical analyses

All experiments utilized n ≥ 3 independent control or experimental samples unless otherwise noted. Statistical analysis and graphical representation were performed using Microsoft Excel 2023. Unpaired or paired two-tailed Student’s *t*-test was used to calculate statistical significance between two groups of data. *P* < 0.05 was considered significant.

## Data availability

The main data supporting the findings of this study are available within the article and its Supplementary files. scRNA-seq data generated in this study will be accessible through the GEO website on publication. scRNA-seq datasets from E13.5 (GSM5949432), E14.5 (GSM5949434), E15.5 (GSM5949438), E16.5 (GSM4674900), and P0 (GSM3781646) and E15.5 skin multimodal snRNA-seq and snATAC-seq data (GSE291330) were downloaded from GEO. The code used to generate a model of Wnt, DKK4, and SOSTDC1 dynamics in embryonic mouse flank skin is available at: https://github.com/AndrewLKrause/Mouse-Flank-Model. Further information and requests for resources and reagents or for the minimum dataset necessary to interpret, verify, and extend the research in the article, should be directed to the corresponding authors H.B. and S.E.M. No restrictions are placed on access to the minimum dataset.

## Contributions

M.X. contributed to conception and design of the project, collected, interpreted, and analyzed data, and drafted the manuscript; H.K., H.T., Y.Z., and M.A. collected and interpreted data; G.G.L., R.S.-U., and D.W. provided mouse models; J.W.T. analyzed data; T.E.W. and A.L.K. generated mathematical models; H.B. and S.E.M. contributed to conception and design of the project, interpreted data, and edited the manuscript. All authors approved the final version for publication.

## Acknowledgements

We thank Heinrich Westphal for *Dkk1*-null mice; the Microscopy and Advanced Imaging CoRE at the Icahn School of Medicine at Mount Sinai (RRID SCR_027237) for microscopy; the Genomics Core Facility at the Icahn School of Medicine at Mount Sinai for single cell analyses; and Jean Richa and the Genetically Engineered Mouse Core at the University of Pennsylvania for generation of *Dkk4^tm1nullMill^* knockout mice. We thank the CECAD *in vivo* research facility for generating and maintaining the *Dkk4^tm1nullBaz^* mouse allele and the Cologne Center for Genomics, which is part of the West German Genome Center, for processing single cell RNA sequencing samples.

