## Supplemental Data for "DKK4 defines boundaries between Wnt-activity^hi^ and Wnt-activity^lo^ cells to form and pattern hair follicles"

### SUPPLEMENTARY DATA


Supplementary Figure 1

Supplementary Figure 2

Supplementary Figure 3

Supplementary Figure 4

Supplementary Figure 5

Supplementary Figure 6

Supplementary Figure 7

Supplementary Table 1

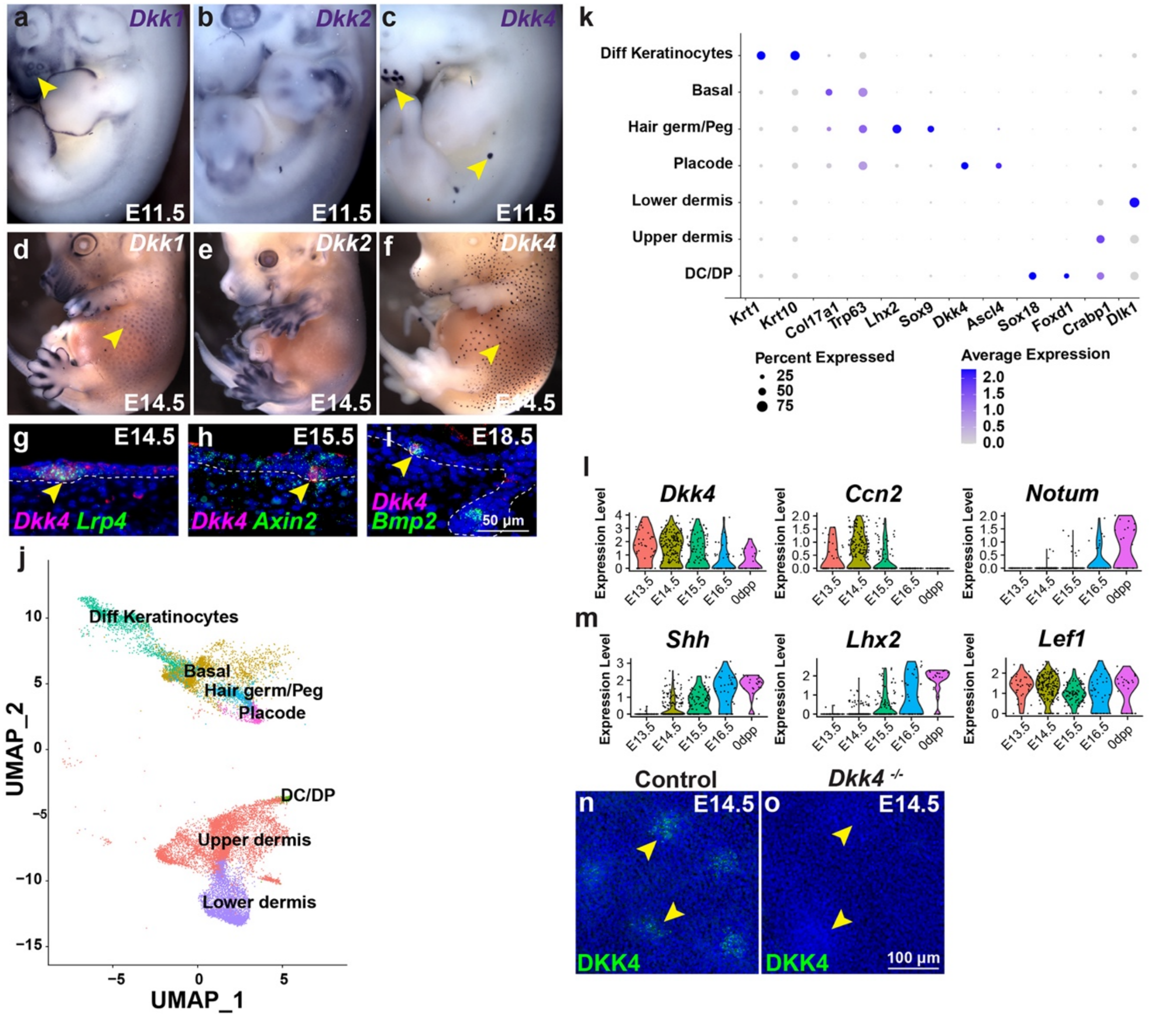


**Supplementary Figure 1. Expression of secreted Wnt inhibitors in successive waves of hair follicle development.** (a - f) Whole-mount ISH with the indicated DIG-labeled probes for *Dkk* genes at E11.5 (a - c) and E14.5 (d - f) shows localization of *Dkk1* mRNA in a ring shape around vibrissa and hair follicle placodes (a, d); absence of *Dkk2* expression in most of the skin (b, e); and *Dkk4* expression in mammary, vibrissa, and hair follicle placodes (c, f); n=3 per experimental condition. (g - i) RNAscope fluorescent assay shows *Dkk4* expression declines through successive waves of hair follicle placode initiation. n=3 per stage. Arrowheads indicate positive ISH signals. (j) UMAP plot of integrated single-cell RNA-seq datasets from E13.5[1], E14.5[1], E15.5[1], E16.5[2], and P0[3] mouse skin, extracted from publicly deposited GEO datasets. (k) Dotplot showing the expression of representative marker genes across major cell populations. (l, m) Violin plots showing expression of secreted Wnt antagonists (l) and hair follicle placode markers (m) within placode cell populations across successive waves of hair follicle development. (n, o) Whole-mount IF staining for DKK4 showing expression of DKK4 protein in control hair follicle placodes (n) and absent signal in $Dkk4^{-/-}$ skin (o) (arrowheads). n=3 per genotype.

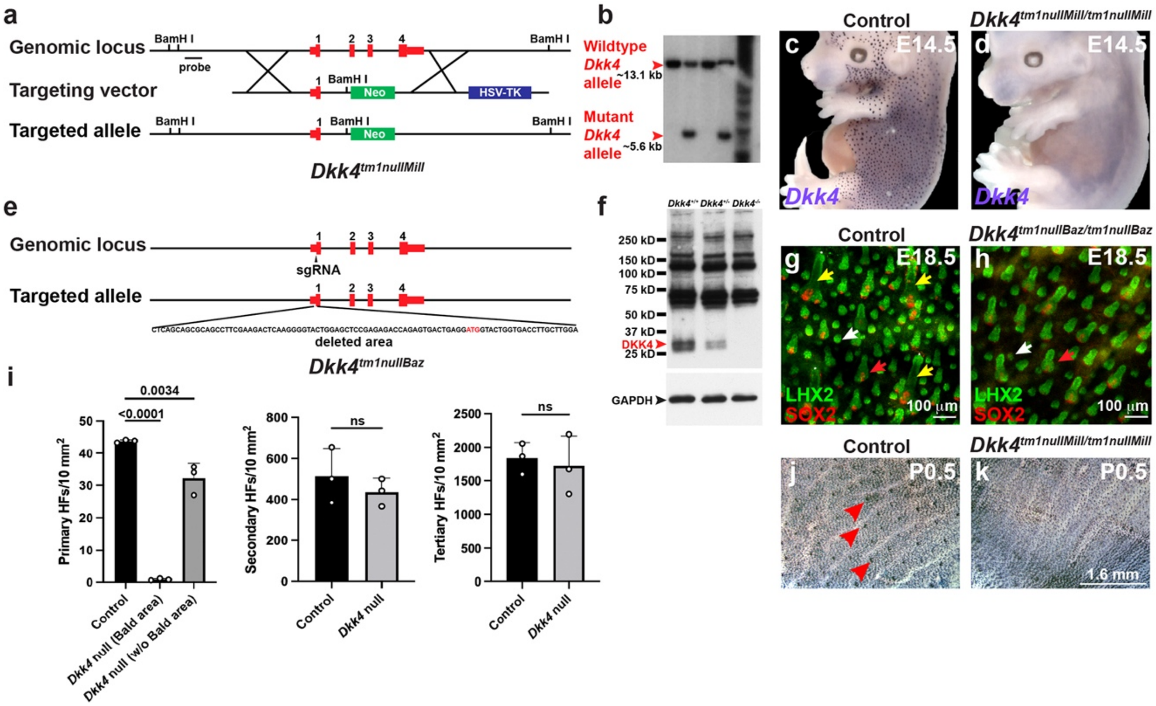


**Supplementary Figure 2. Generation of *Dkk4* mutant mice and quantitation of hair follicle defects.** (a - d) Generation of $Dkk4^{tm1nullMill}$ mouse line. The knockout was verified by Southern blot (b) and whole mount ISH (c, d). (e - f) Generation of $Dkk4^{tm1nullBaz}$ allele using CRISPR/Cas9. Loss of DKK4 protein was confirmed by western blot (f; n=3). (g, h) Whole-mount IF staining for epithelial hair follicle marker LHX2 (green) and DC/papilla marker SOX2 (red) at E18.5 reveals loss of primary hair follicles (yellow arrows) and presence of secondary (red arrows) and tertiary (white arrows) hair follicles in $Dkk4^{tm1nullBaz}$ mutant compared with littermate control flank skin. (i) Quantification of E18.5 IF data. For analysis of primary hair follicles, data were evaluated using one-way ANOVA followed by Dunnett’s multiple comparisons test to compare the control group with the *Dkk4* null groups (with or without the bald area). For analyses of secondary and tertiary hair follicles, comparisons between two groups (control vs. *Dkk4* null) were performed using a two-tailed unpaired t-test with Welch's correction. P-values $< 0.05$ were considered statistically significant. (j, k) Whole-mount alkaline phosphatase staining at P0.5 reveals loss of primary hair follicles (red arrowheads) and presence of secondary and tertiary hair follicles in $Dkk4^{tm1nullMill/tm1nullMill}$ mutants. $N \geq 3$ mice were analyzed per genotype per experimental condition.

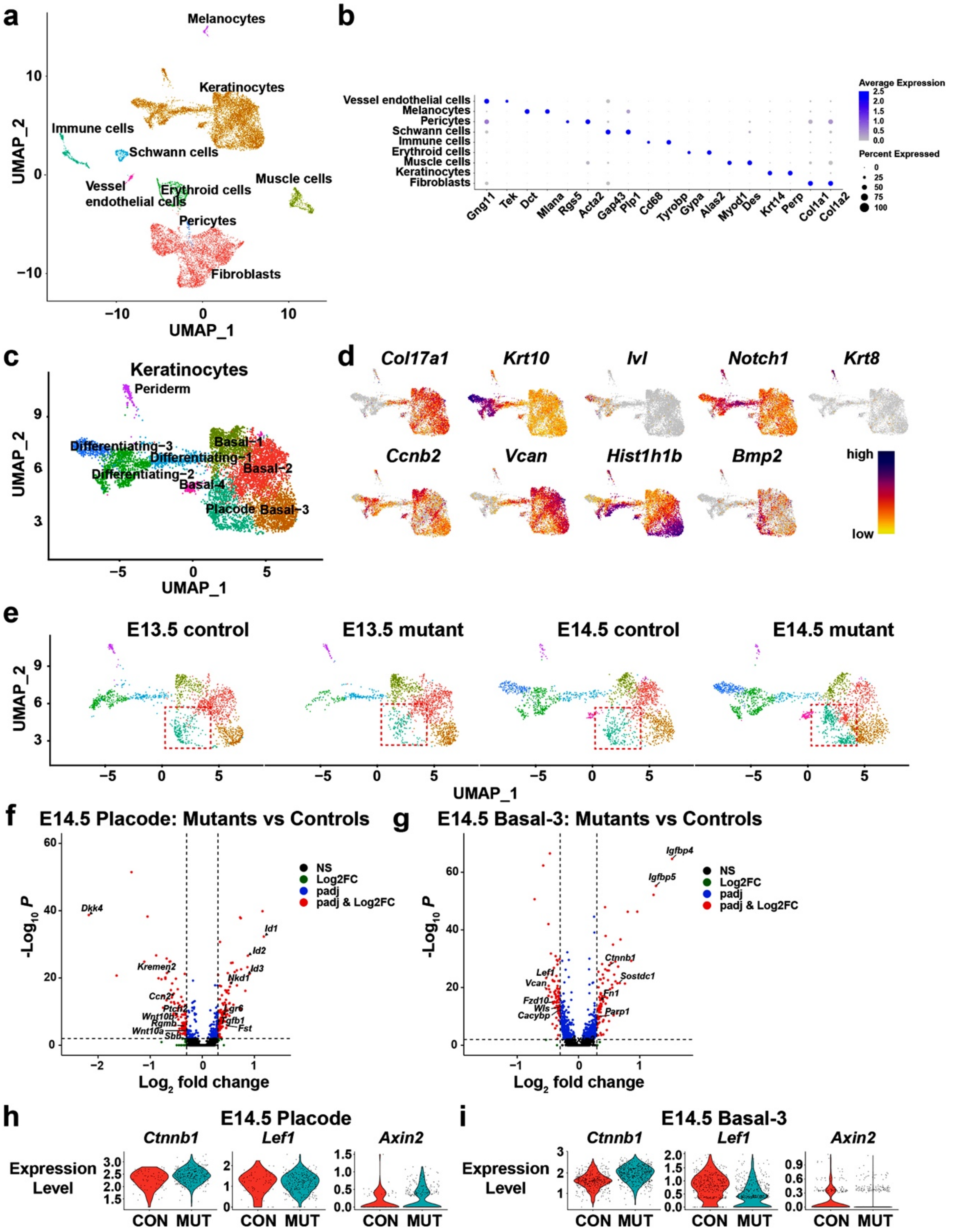


**Supplementary Figure 3. Single-cell RNA-seq analysis of epidermal keratinocytes from *Dkk4* control and mutant embryos.** (a, b) Integrated scRNA-seq datasets from E13.5 and E14.5 control and mutant samples. Annotation of major cell populations (a) was based on marker gene expression visualized by dot plot (b). (c) UMAP visualization of integrated keratinocyte populations, color-coded by cell identity. (d) Expression of representative marker genes projected onto the UMAP plot to define keratinocyte subtypes, with dark purple indicating high expression and grey indicating low or no expression (log-normalized UMI counts). (e) UMAP plots showing the sample origin (E13.5 control, E13.5 mutant, E14.5 control, E14.5 mutant), with red dashed boxes highlighting altered placode patterning in mutants. (f, g) Volcano plots showing genes upregulated or downregulated in mutant E14.5 placode (f) and Basal-3 populations (g). Differentially expressed genes were defined as $padj < 0.01$ and $Log_2FC < -0.3$ or $Log_2FC > 0.3$. (h, i) Violin plots comparing expression of Wnt pathway genes between control and mutant samples in placode (h) and Basal-3 (i) populations at E14.5.

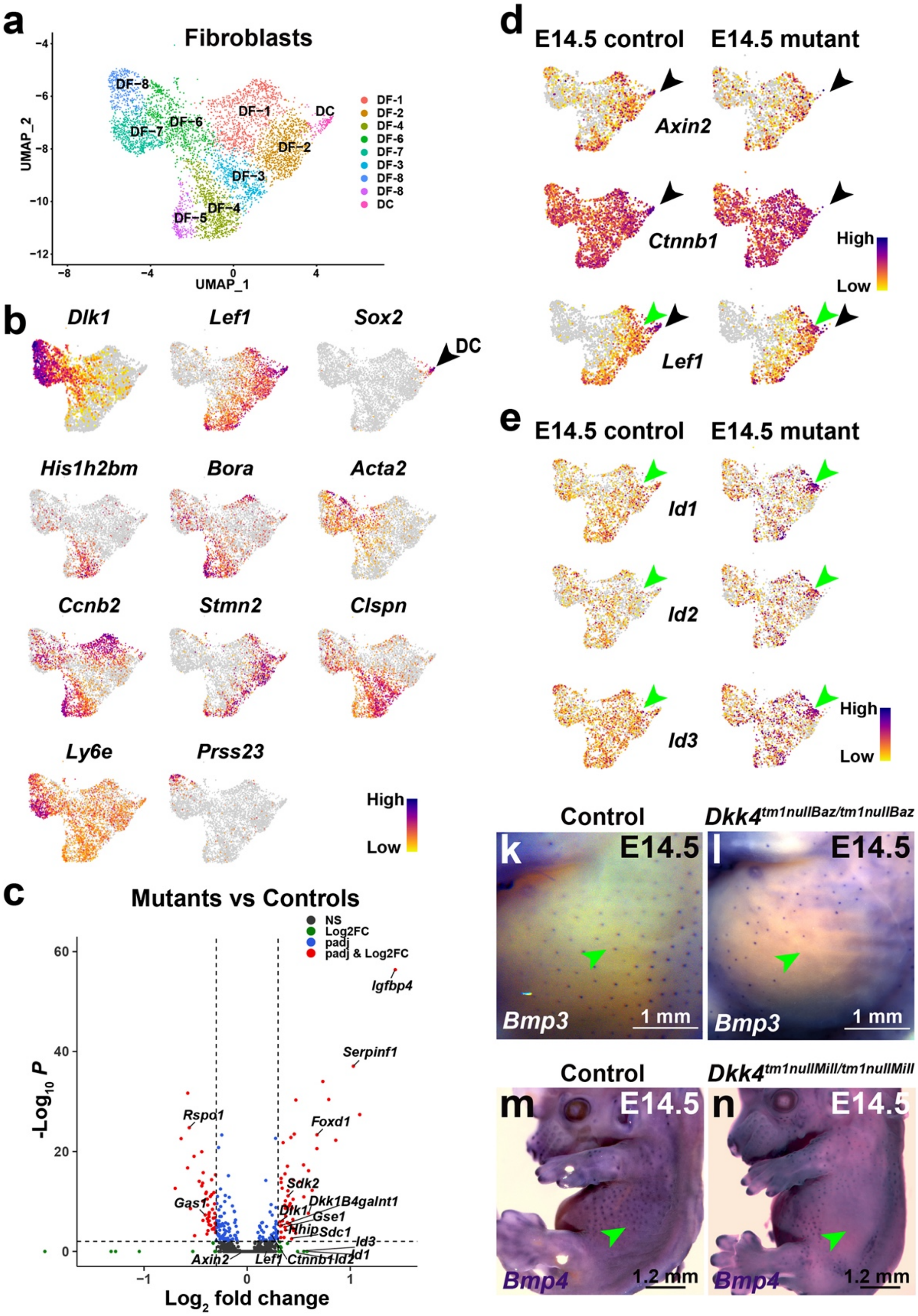


**Supplementary Figure 4. Stalled DC development in *Dkk4* mutant flank skin.** (a) UMAP visualization of integrated dermal fibroblast populations, color-coded by cell identity. (b) Expression of representative marker genes projected onto the UMAP to define upper and lower dermal fibroblast subsets, with $Dlk1^{hi}$ marking lower dermis and $Lef1^{hi}$ marking upper dermis. Dark purple indicates high expression; grey indicates low or no expression (log-normalized UMI counts). (c) Volcano plot showing genes upregulated or downregulated in mutant E14.5 DF-2 populations. Differentially expressed genes were defined as padj<0.01 and $Log_2FC < -0.3$ or $Log_2FC > 0.3$. (d) UMAP plots showing expression of Wnt signaling components in control and mutant DF-2 populations. Note loss of $Axin2^+$ and $Ctnnb1^+$ DC populations (black arrowheads) and enhanced *Lef1* expression in a population adjacent to the DC (green arrowheads) in *Dkk4* mutants compared with controls. (e) UMAP plots showing expression of *Id1*, *Id2* and *Id3* in control and mutant DF-2 populations. Expression of all three genes is elevated in a population adjacent to the DC (green arrowheads) in *Dkk4* mutants compared with controls. (k-n) Whole mount ISH for the DC markers *Bmp3* (k, l) and *Bmp4* (m, n) confirmed their reduced expression in E14.5 $Dkk4^{tm1nullBaz}$ and $Dkk4^{tm1nullMill}$ mutant flank skin, respectively (green arrowheads). $N \geq 3$ mice were analyzed per genotype per experimental condition in (k - n).

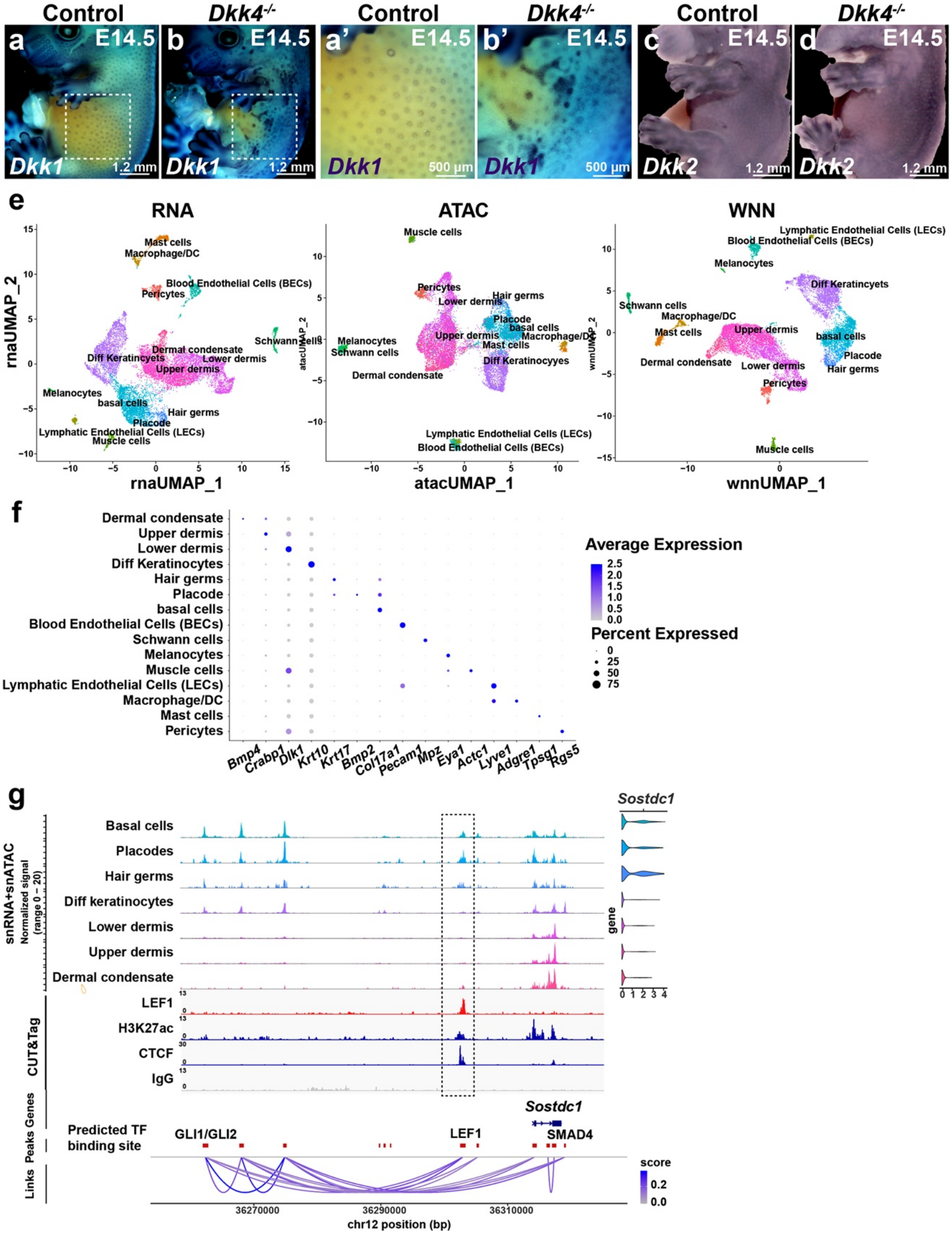


**Supplementary Figure 5**. **Compensatory upregulation of secreted Wnt inhibitors in *Dkk4* mutant skin.** (a - b′) Whole-mount ISH of E14.5 control and *Dkk4* mutant embryos with DIG-labeled *Dkk1* probe reveals increased *Dkk1* expression in mutants. Boxed areas in (a, b) are shown at higher magnification in (a’, b’), respectively. (c, d) *Dkk2* expression is similar in control and mutant embryos. $N \geq 3$ mice analyzed per genotype per experimental condition in (a - d). (e)

UMAP visualizations of single-cell RNA-seq, ATAC-seq, and paired weighted nearest-neighbor (WNN) integration of E15.5 dorsal skin. (f) Expression of key cell population markers projected onto the WNN UMAP confirms accurate identification of major cell types. (g) Visualization of pseudobulk chromatin accessibility tracks of the *Sostdc1* gene locus with selected cell populations. Violin plots were generated to show relative gene expression. Cis-regulatory interactions were analyzed with Cicero R package. CUT&Tag tracks visualized in the IGV browser were aligned with the ATAC-seq profiles. An ATAC peak overlapping with CUT&Tag signals is highlighted with a dashed rectangle.

**a**

| | Effect on | | | | |
|---|---|---|---|---|---|
| **Effect of** | **Morphogen** | WNT | DKK4 | SOSTDC1 | CTGF |
| | WNT | + | + | + | + |
| | DKK4 | - | - | - | 0 |
| | SOSTDC1 | - | - | - | 0 |
| | CTGF | - | - | - | - |

**b**

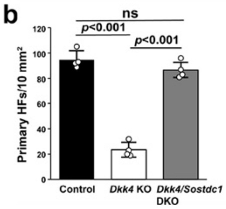


**Supplementary Figure 6. Presumptive activator and inhibitory influences and quantitation of primary hair follicle patterning rescue in *Dkk4*$^{-/-}$ *Sostdc1*$^{-/-}$ double mutants.**
(a) Presumptive activator and inhibitory influences between key diffusible signaling molecules used in generating the reaction-diffusion model shown in Fig. 6f. Note that gene expression and signaling molecules were considered together as a single quantity in the model, resolving only the tissue-level patterning in the epithelium. The model assumes existence of a backup negative feedback Wnt inhibitor, here represented by CTGF. “+” represents upregulation and “-“ represents downregulation under the various conditions. (b) Quantification of $GFP^{+}$ primary hair follicles in the flank regions of E16.5 *Krt17-GFP*, *Krt17-GFP Dkk4*$^{-/-}$, and *Krt17-GFP Dkk4*$^{-/-}$ *Sostdc1*$^{-/-}$ embryos. Four embryos per genotype were analyzed; hair follicles were counted within a 10 $mm^2$ area of the flank skin of each embryo. Error bars represent SD. ns, not significant.

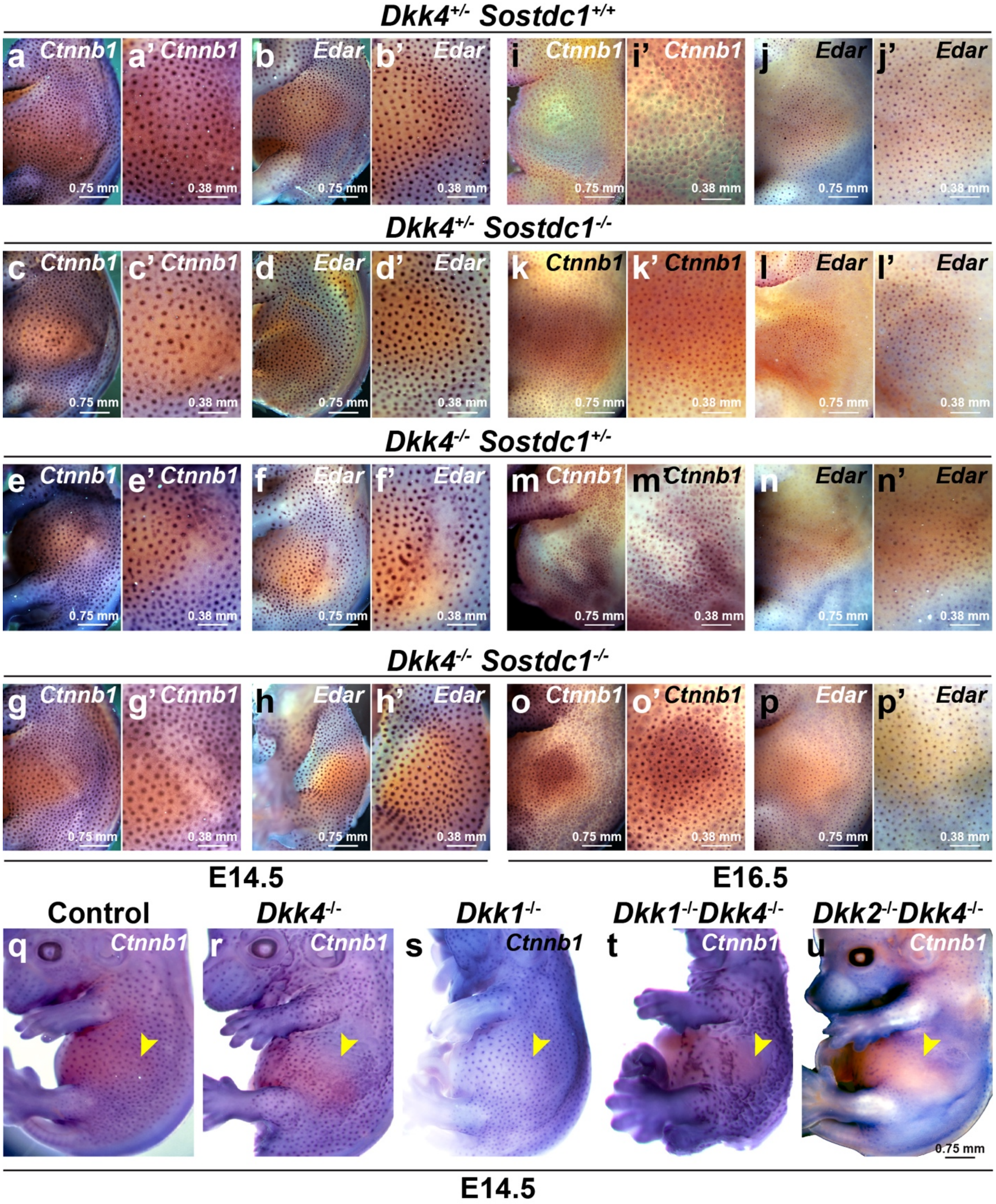


**Supplementary Figure 7. Co-deletion of *Sostdc1* but not *Dkk1* or *Dkk2* rescues primary hair follicle patterning in *Dkk4* mutants.** (a - p’) Whole mount ISH with DIG-labelled probes for *Ctnnb1* and *Edar* as indicated in embryos of genotypes $Dkk4^{+/-}$ $Sostdc1^{+/+}$ (a - b’, I - j’), $Dkk4^{+/-}$ $Sostdc1^{-/-}$(c - d’, k - l’), $Dkk4^{-/-}$ $Sostdc1^{+/-}$ (e - f’, m - n’), and $Dkk4^{-/-}$ $Sostdc1^{-/-}$ (g - h’, o -

p’) at E14.5 (a - h’) and E16.5 (l - p’) shows rescue of hair follicle patterning defects in $Dkk4^{-/-}$ $Sostdc1^{-/-}$ double homozygous mutant compared with $Dkk4^{+/-}$ $Sostdc1^{+/+}$ control embryos. Panels (a’ - p’) are higher magnification views of the embryos shown in (a - p). (q - u) Whole mount ISH for *Ctnnb1* shows that *Dkk1* deletion does not affect primary hair follicle patterning (q, s) and co-deletion of *Dkk1* (t) or *Dkk2* (u) with *Dkk4* fails to rescue hair follicle patterning defects caused by loss of *Dkk4* (r) (arrowheads). $N \geq 3$ mice were analyzed per genotype per experimental condition.

| **GENOTYPING PRIMERS** | |
| --- | --- |
| $Dkk4^{wildtype}$-F | 5’ CATGTCGACGTCGAGATAGGCATAAATTTCTATC 3’ |
| $Dkk4^{wildtype}$-R | 5’ GATGCGGCCGCCAATTTTACTTCAAAGCTCG 3’ |
| $Dkk4^{nullmillar}$-F | 5’ CATGTCGACGTCGAGATAGGCATAAATTTCTATC 3’ |
| $Dkk4^{nullmillar}$-R | 5’ CGCCTTCTTGACGAGTTCTTCTG 3’ |
| $Dkk4^{tm1nullBaz}$-F | 5’ CGGAAGAGTATGCTGGTCAG 3’ |
| $Dkk4^{tm1nullBaz}$-R | 5’ ACTTAGAGGTGAGGGCGC3’ |

**Supplementary Table 1. Primers used for genotyping the indicated alleles of *Dkk4*.**
